# Oxysterols suppress NK cell cytotoxicity and are associated with rapid membrane disruption and delayed metabolic inhibition

**DOI:** 10.64898/2026.12.22.776042

**Authors:** Chloe Choi, Cathal Keane, Mona S Alharbi, Dina Baier, Ella Rogerson, Claire Fergus, Sakshi Sankhla, Xinyuan Wang, Ioannis Tsalkitzis, Kyle Plunket, Afnan Ahmed, Bernhard Drotleff, Cristhiane Favero Aguiar, Vincent Kelly, Clair M. Gardiner, David K. Finlay

## Abstract

Oxysterols are immunomodulatory lipids with emerging roles in tumour microenvironments, but their impact on natural killer (NK) cell function remains unclear. Here we show that multiple side-chain-oxidised oxysterols, including 24-hydroxycholesterol (24-HC), 25-HC and 27-HC, suppress NK cell cytotoxicity, granzyme B and perforin expression, and interferon-γ production. Mechanistically, oxysterols suppress SREBP-dependent metabolic reprogramming during NK cell activation. However, cytotoxicity is impaired within hours of exposure, before major metabolic changes become apparent. This early functional defect is accompanied by alterations in membrane order, motility and cell polarisation. Acute oxysterol exposure disrupts plasma membrane order, reduces NK cell motility, and impairs cell polarisation. In human NK-92 cells, oxysterols similarly suppress cytotoxicity and membrane organisation, while enforced expression of the oxysterol-metabolising enzyme CYP7B1 restores function despite persistent membrane alterations. Together, these data reveal temporally distinct early and late cellular responses to oxysterol exposure, with rapid alterations in membrane organisation accompanying early functional impairment and broader metabolic suppression emerging at later timepoints.

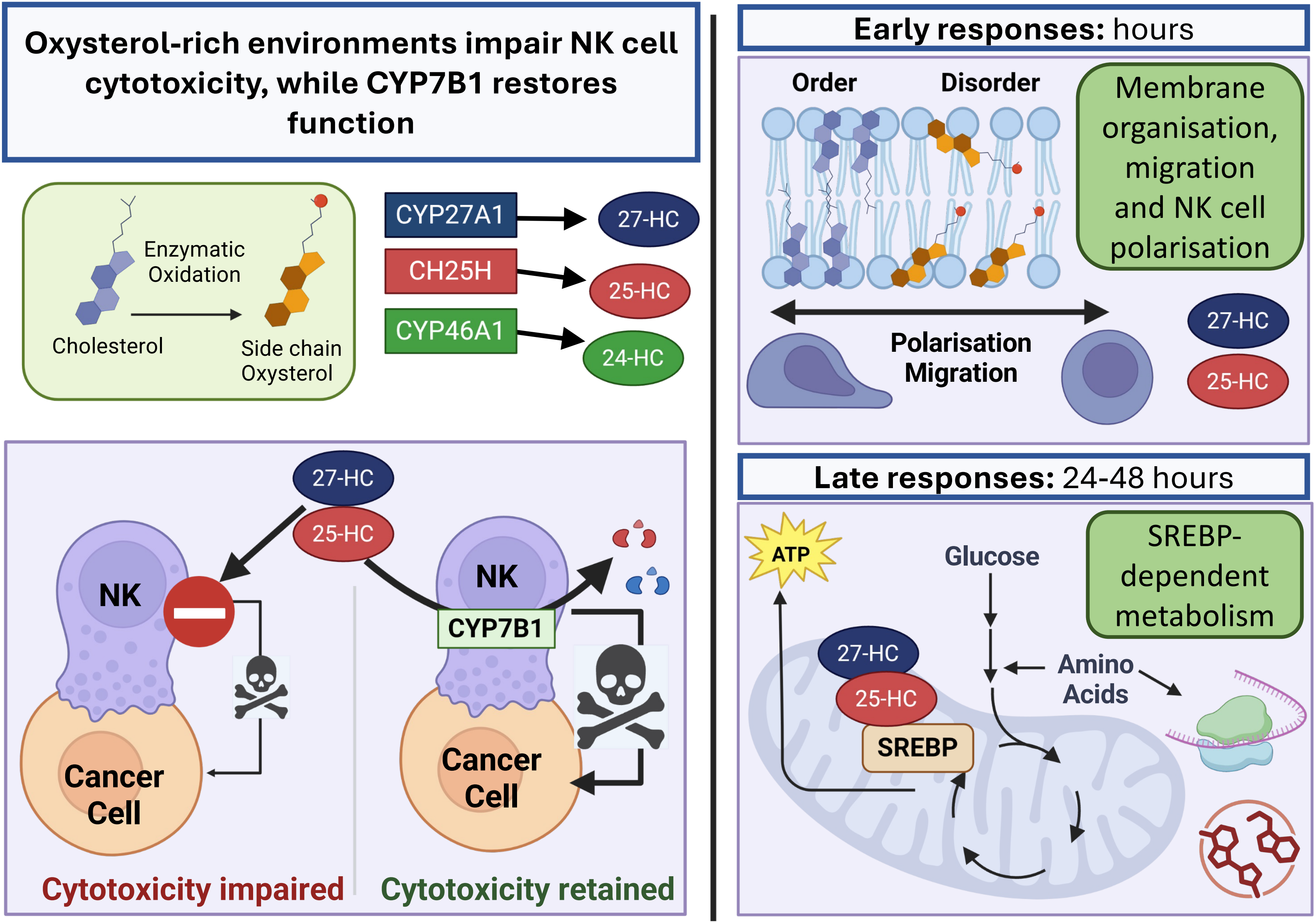

## Introduction

Natural killer (NK) cells are innate cytotoxic lymphocytes that provide rapid immune surveillance against virally infected and malignant cells. Unlike cytotoxic T lymphocytes, NK cells do not require prior antigen priming but instead rely on the dynamic integration of activating and inhibitory receptor signals to trigger effector responses. Experimental evidence indicates that NK cells play a non-redundant role in tumour control: disruption of perforin-dependent cytotoxicity leads to spontaneous lymphoma development in mice, and loss of key activating receptors such as NKG2D compromises immune surveillance in spontaneous and transgenic tumour models^1,2^. Together with clinical observations linking impaired NK cell function to cancer progression, these findings establish NK cells as critical effectors of tumour immune control^3^.

The intrinsic cytotoxic capacity and relative safety profile of NK cells have made them attractive candidates for cancer immunotherapy^4^. In contrast to T cells, NK cells display a markedly reduced propensity to induce graft-versus-host disease, facilitating the development of allogeneic “off-the-shelf” NK cell therapies derived from diverse sources, including peripheral blood, umbilical cord blood, immortalised NK cell lines, and induced pluripotent stem cells. While encouraging clinical responses have been achieved in haematological malignancies such as acute myeloid leukaemia, chronic lymphocytic leukaemia, and acute lymphoblastic leukaemia, NK cell therapies have shown limited efficacy in solid tumours, including melanoma. This disparity highlights the presence of potent tumour microenvironment (TME) driven suppressive mechanisms that blunt NK cell effector function.

One major barrier to NK cell function in solid tumours is metabolic suppression imposed by the TME. NK cell activation by cytokines involves rapid metabolic reprogramming, including increased glycolysis and mitochondrial activity^5,6^. The sterol regulatory element-binding proteins (SREBPs) shape the metabolic configuration of cytokine-activated NK cells by coordinating glycolytic and mitochondrial metabolism through engagement of a non-canonical tricarboxylic acid (TCA) cycle, thereby supporting the demands of effector molecule production and cytotoxic function^5,7^. Disruption of these metabolic programs impairs NK cell cytotoxicity and cytokine secretion^5,8^.

Altered cholesterol metabolism is a prominent feature of many tumour microenvironments and has complex effects on antitumour immunity. Excess cholesterol accumulation within tumours has been shown to drive CD8⁺ T-cell exhaustion and impaired effector function^9,10^, while other studies demonstrate that enhanced intrinsic cholesterol biosynthesis can support T-cell effector responses^11^, underscoring the context-dependent nature of cholesterol regulation in immunity. In NK cells, increased plasma-membrane cholesterol content and stiffness have been reported to enhance immune synapse stability and cytotoxic activity^12,13^. Importantly, however, cholesterol itself must be distinguished from its oxidized derivatives, oxysterols like 25-hydroxycholesterol (25-HC), which exert distinct and often immunosuppressive effects^5^.

Oxysterols are oxygenated cholesterol metabolites generated either enzymatically or through non-enzymatic oxidative processes, and they accumulate in inflammatory and tumour settings.

Oxysterols regulate cholesterol homeostasis primarily by inhibiting SREBP activation and by serving as ligands for liver X receptors (LXRs), which transcriptionally regulate lipid metabolism, cholesterol transport and membrane composition. In the immune system, 25-HC is produced predominantly by myeloid cells expressing cholesterol-25-hydroxylase (CH25H)^14,15^, whereas 27-hydroxycholesterol (27-HC), generated by CYP27A1^16,17^, is elevated in multiple cancer types and has been associated with adverse clinical outcomes. The local abundance of these oxysterols is further shaped by metabolic enzymes such as CYP7B1, which converts 25-HC and 27-HC into 7α-hydroxylated metabolites, and SULT2B1, which sulfonylates cholesterol oxysterols including 25-HC and 24-HC, limiting bioactivity^18–21^. Previous work has shown that 25-HC can suppress NK cell metabolism and effector function through inhibition of SREBP activation, suggesting that oxysterol accumulation may represent a potent and underappreciated mechanism of NK cell suppression in solid tumours^5^. However, it remains unclear whether the sensitivity of NK cells to oxysterol-mediated suppression varies according to activation state or inflammatory context.

In this study, we investigate the impact of multiple tumour-associated oxysterols on murine and human NK cells. We show that 24-HC, 25-HC and 27-HC are potent inhibitors of NK cell cytotoxicity and that sensitivity to oxysterol-mediated suppression is influenced by prior activation state. Oxysterol exposure suppresses SREBP-dependent metabolic responses and is associated with rapid alterations in plasma-membrane order, motility and cell polarisation. Finally, we demonstrate that enforced expression of CYP7B1 in the clinically relevant NK-92 cell line restores cytotoxicity in the presence of suppressive oxysterols. Together, these findings identify oxysterol metabolism as a modifiable barrier to NK cell function and suggest strategies to improve NK cell-based immunotherapies in oxysterol-rich tumour microenvironments.

## Materials and Methods

### Animals

Male and female mice were maintained under institutional, EU and Health Products Regulatory Authority guidelines, with approval from the University of Dublin ethical review board. Subcutaneous tumours were established by injection of 0.5×10^6^ LLC cells in 100 μL PBS into the flank using a 27 G needle. Tumour growth was monitored by calliper measurements every 2 days for 14 days. Serum was collected by submandibular or cardiac puncture and isolated by centrifugation (10,000 g, 5 min).

### Cell Lines and Culture

LLC, RMA/S and K562 cell lines (ATCC) were cultured at 37 °C, 5% CO₂ in DMEM (LLC), RPMI (RMA/S) or IMDM (K562) supplemented with 10% FCS, 1% penicillin/streptomycin and 2 mM glutamine. NK-92 IL-2-dependent (CRL-2407) and IL-2-independent (CRL-2408) cells (ATCC) were cultured in RPMI supplemented with 0.2 mM myo-inositol, 10 μM β-mercaptoethanol, 0.02 mM folic acid, 12.5% horse serum, 12.5% FCS, 1% penicillin/streptomycin and 2 mM glutamine. IL-2-dependent NK-92 cells were maintained with IL-2 (6 ng/mL). Where indicated, cells were treated for 18-h with 25-HC (0.25-5 μM), 27-HC (0.25-10 μM), PF-429242 (10 μM) or 7-ketocholesterol (7-KC, 10 μM).

### Primary NK cell expansion and stimulation

Splenocytes from naïve C57BL/6 mice were cultured for 6 days in RPMI supplemented with 10% FCS, 1% penicillin/streptomycin, 2 mM glutamine, 10 μM β-mercaptoethanol and IL-15 (10 ng/mL), called cultured IL-15 expanded NK cells throughout. On day 6, cultured typically contained >75% NK cells, which were stimulated with IL-2 (20 ng/mL) and IL-12 (10 ng/mL); control cells were maintained in IL-15 (5 ng/mL). Where indicated, cultures were treated with 22R-HC, 22S-HC, 24-HC (each 5 μM), 25-HC (2.5 μM), 27-HC (5 μM), PF-429242 (10 μM) or 7-KC (10 μM). The concentrations of 25-HC and 27-HC used in the initial studies were selected based on preliminary dose-response experiments and prior work demonstrating suppression of NK cell function by oxysterols. A higher concentration of 27-HC was used because 27-HC is typically more abundant than 25-HC in tumour-associated settings and was the predominant circulating oxysterol detected in tumour-bearing mice.

### Cytotoxicity assay

Target cells (RMA/S or K562) were labelled with calcein AM (10 μM, 30 min, 37 °C), washed and co-cultured with NK cells at effector:target ratios of 5:1, 2:1 and 1:1 for 3-h. Spontaneous and maximal release were determined from untreated or Triton X-100-treated target cells (0.2%), respectively. Fluorescence in supernatants was measured (Ex 495 nm / Em 515 nm), and specific lysis was calculated as ((experimental − spontaneous)/(maximum − spontaneous))×100.

### Flow cytometry

Cells were stained for viability and surface markers at 4 °C for 20 min, fixed and permeabilised (Cyto-Fast Fix/Perm) for intracellular staining. For cytokine analysis, cells were incubated with GolgiPlug for 4-h. Dead cells were excluded using Zombie NIR. Data were acquired on BD Canto II or LSRFortessa cytometers and analysed with BD DIVA and FlowJo 10 software^22^. Mouse and human antibodies, fluorophores, clones and dilutions are provided in Key Resources Table.

### Oxysterol quantification

Oxysterols were quantified by LC-MS/MS at the European Molecular Biology Laboratory (Heidelberg). Serum, NK-92 cells (1×10^6^) and culture supernatants were extracted using methanol, MTBE and internal standards (Oxysterol SPLASH mix) with BHT as antioxidant, followed by phase separation, drying under nitrogen and reconstitution in methanol. Samples were analysed on an Agilent Infinity II BioLC coupled to a QTRAP 6500+ mass spectrometer in positive ESI mode with chromatographic separation on a C18 column. Quantification was performed using five-point calibration curves and internal standard normalisation. Samples were analysed in randomised order with pooled QC samples injected throughout the run to monitor performance. Detailed MRM transitions and instrument parameters are provided in Supplementary Table 1.

### Protein synthesis assay (OPP incorporation)

Global protein synthesis was assessed using O-propargyl puromycin (OPP). Cells were stained for surface markers and incubated with OPP (20 μM, 30 min, 37 °C). Cells were fixed (1% PFA), permeabilised (PBS containing 1% BSA and 0.01% saponin), and subjected to click chemistry using copper sulfate, sodium ascorbate, THPTA and Alexa Fluor 488-azide. Samples were analysed by flow cytometry.

### Mitochondrial staining

Mitochondrial mass and membrane potential were assessed using MitoTracker™ Green (100 nM) and TMRM (100 nM) following 30 min incubation at 37 °C. Where indicated, oligomycin (2 μM) or FCCP (2.5 μM) were used to induce mitochondrial hyperpolarisation or depolarisation, respectively. Cells were analysed by flow cytometry.

### Transferrin uptake

Cells were incubated with fluorescent transferrin (5 μg/mL, 10 min, 37 °C) in serum-free RPMI supplemented with 5% BSA. Excess unlabelled holotransferrin (500 μg/mL) was used as a competition control. Uptake was terminated by ice-cold acid wash, followed by surface staining and flow cytometric analysis.

### Kynurenine uptake

Cells were incubated with kynurenine (200 μM, 5 min, 37 °C). BCH (10 mM) was used to inhibit SLC7A5, and leucine (5 mM) served as a competition control. Uptake was terminated by fixation (4% PFA), and fluorescence was measured by flow cytometry^23^.

### Membrane order

Membrane lipid order was assessed using Di-4-ANEPPDHQ (0.5 μM, 20 min, 4 °C). Cells pre-treated with 7-ketocholesterol (10 μM, 18h) were used as a positive control. Samples were analysed by flow cytometry, and ratiometric generalised polarisation (GP) was calculated as (MFI_585_ – MFI_670_)/(MFI_585_ + MFI_670_).

### Quantitative PCR

RNA was isolated using the RNeasy Mini Kit (Qiagen), with on-column DNase digestion (Qiagen) performed where indicated. RNA quantity and purity were assessed spectrophotometrically. cDNA was synthesised using qScript SuperMix (Quantabio). Quantitative PCR was performed using SYBR Green detection on a QuantStudio 3 system (Applied Biosystems). Gene expression was normalised to endogenous control genes and analysed using the ΔCt or ΔΔCt methods. Primers are provided in Supplementary Table 2. <u>Srebp target genes:</u> Acly, ATP citrate lyase; Hmgcs1, 3-hydroxy-3-methylglutaryl-CoA synthase 1; Acat2, acetyl-CoA acetyltransferase 2; <u>Control genes:</u> Rplp0, ribosomal protein lateral stalk subunit P0; Gapdh, Glyceraldehyde-3-phosphate dehydrogenase; Hprt, hypoxanthine-guanine phosphoribosyltransferase.

### Seahorse metabolic analysis

Extracellular acidification rate (ECAR) and oxygen consumption rate (OCR) were measured using a Seahorse XFe-96 Analyser (Agilent). Purified IL-15-expanded NK cells (2×10^5^ per well) or NK-92 cells (2×10^4^ per well) were analysed following sequential addition of oligomycin (2 μM), FCCP (1 μM) or BAM15 (2.5 μM), rotenone (100 nM) plus antimycin A (4 μM), and 2-deoxyglucose (30 mM). Basal glycolysis, glycolytic capacity, basal respiration and maximal respiration were calculated from these measurements.

### Live-cell imaging of NK cell motility

NK cells were isolated using a negative selection kit and labelled with CellTracker™ Deep Red (1 μM, 20 min, 37 °C). Cells were plated in 96-well plates, briefly centrifuged and imaged using an IncuCyte live-cell imaging system with images acquired every 2 min for >2h. Cell tracking was performed using with the Trackmate 7 plugin^24^ and ImageJ software^25^, and migration was quantified by speed, displacement and total track length.

### Transwell chemotaxis assay

NK cells were isolated using a negative selection kit and placed in 5 μm pore-size transwell inserts and allowed to migrate towards CCL2 (100 ng/mL) for 4 h at 37 °C. Control wells lacking chemokine were included for each sample. Migrated cells were quantified, and chemotaxis index was calculated as the ratio of migrated cells in the presence versus absence of CCL2.

### Membrane order imaging

NK cells were isolated using a negative selection kit and adhered to poly-L-lysine-coated imaging dishes, followed by staining with Di-4-ANEPPDHQ (2 μM, 30 min, 37 °C). Imaging was performed using a Leica TCS SP8 confocal microscope. Fluorescence emission was collected in ordered (500-580 nm) and disordered (620-750 nm) channels following 488 nm excitation.Images were analysed using ImageJ, and ratiometric generalised polarisation (GP) maps were generated as previously described^26^. Plasma membrane regions were segmented and GP values quantified at the pixel level. Cell morphology was assessed from membrane staining, with circularity calculated as 4π(area/perimeter^2^) and roundness as (4xarea)/( πxFeret’s diameter²).

### Quantitative Proteomics

NK-92 cells were sorted using FACS Aria Fusion Cell Sorter (BD), and snap frozen in liquid nitrogen before quantitative proteomics was carried out at the University of Dundee. Samples were lysed in 5% SDS, 50 mM TEAB, sonicated, and treated with benzonase (15 min, 37 °C). Protein concentration was determined by MicroBCA (Pierce). Proteins were processed using S-Trap Micro columns (Protifi), reduced (DTT), alkylated (iodoacetamide), and digested with trypsin (Pierce; overnight plus 6h). Peptides were eluted, dried, and resuspended in 1% formic acid. Peptides were analysed on an Exploris 480 mass spectrometer coupled to an Ultimate 3000 UHPLC (Thermo Scientific) using a 140 min gradient (3–80% acetonitrile, 0.1% formic acid) at 300 nL/min on PepMap C18 trapping and analytical columns. Data were acquired in DIA mode (MS1: 120,000 resolution; MS/MS: 30,000 resolution; variable isolation windows; NCE 25.5–30%). RAW files were converted to HTRMS and analysed in Spectronaut v17 (directDIA) against the human proteome with standard variable modifications (oxidation [M], acetyl [protein N-term], deamidation [NQ]) and carbamidomethyl (C) as fixed. FDR was set to 1% and quantification performed using Spectronaut (Quant 2.0, global median normalisation). Protein copy numbers were estimated in Perseus (proteomic ruler)^27^.

### Live-cell cytotoxicity imaging

NK-92–mediated killing of K562 target cells was assessed by live-cell imaging. NK-92 cells were labelled with CellTracker™ Deep Red and K562 cells with calcein AM, and co-cultured at a 1:1 ratio (1×10^4^ cells each per well). Images were acquired every 2 min for 4h using an IncuCyte live-cell imaging system. Cytotoxicity was quantified from the loss of calcein fluorescence, normalised to signal at 30 min to account for cell settling. Image analysis was performed using ImageJ.

### Generation of CYP7B1-expressing NK-92 cells

Targeted integration of CYP7B1 into the H11 safe-harbour locus of NK-92 cells was achieved using CRISPR–Cas9–mediated homology-directed repair. A single-guide RNA (sgRNA) targeting the human H11 locus (Hipp11) was pre-assembled with recombinant SpCas9 protein to form a ribonucleoprotein (RNP) complex, as previously described (Browning et al., 2020). The RNP was co-delivered with a purified linear double-stranded DNA donor template containing an SFFV promoter-driven CYP7B1 cDNA followed by an internal ribosome entry site (IRES), a neomycin resistance cassette, and an SV40 polyadenylation signal. The expression cassette was flanked by 5′ and 3′ homology arms corresponding to the H11 locus to direct site-specific integration. Following delivery, cells were subjected to neomycin selection to enrich for cells with stable targeted insertion at the H11 locus.

### Immunoblotting

NK-92 cells (1×10^6^) were lysed in SDS sample buffer and proteins separated by SDS-PAGE (10% gels) followed by transfer to nitrocellulose membranes. Membranes were briefly stained with Ponceau S to confirm transfer, blocked in 5% BSA in TBST, and incubated with primary antibodies overnight at 4 °C. After washing, membranes were incubated with HRP-conjugated secondary antibodies and developed using enhanced chemiluminescence. Signals were detected using a GelDoc imaging system.

### Statistical analysis

Statistical analyses were performed using GraphPad Prism (v10). Prior to statistical analysis, datasets were assessed for normality using the Shapiro-Wilk test and for similarity of variance between groups. Data were analysed using two-tailed parametric or non-parametric tests as appropriate. Comparisons between two groups were performed using unpaired t-tests or Mann-Whitney tests. For analyses involving more than two groups, planned pairwise comparisons were adjusted for multiple testing using Tukey’s, Dunn’s or Šidák’s procedures as appropriate. Only pre-specified comparisons were tested unless otherwise stated. Imaging and single-cell datasets containing multiple cells derived from the same biological replicate were analysed using linear mixed-effects models to account for pseudoreplication. In these analyses, treatment and experimental condition were included as fixed effects, while biological replicate (experiment) was included as a random effect. Model fitting and hypothesis testing were performed in R (version 4.5.3) using the lme4 package, with significance testing of fixed effects performed using Type III ANOVA implemented in the lmerTest package. Where appropriate, post hoc multiple-comparison testing was performed using estimated marginal means with adjustment for multiple testing. Results of mixed effect modelling are found in Supplementary Table 3. Significance was assigned at p < 0.05.

## Results

### Oxysterols suppress NK cell cytotoxicity and are enriched in tumour settings

To determine how distinct oxysterols affect NK cell function, splenocytes were stimulated with IL-2 and IL-12 in the presence of individual hydroxycholesterol species, and cytotoxicity against RMA/S target cells was assessed. Cytokine stimulation induced robust NK cell cytotoxicity, which was markedly reduced by the side-chain-oxidised oxysterols 24-hydroxycholesterol (24-HC), 25-HC, and 27-HC (Fig. 1A). In contrast, 22R-HC and 22S-HC had minimal or no effect on cytotoxic activity. Degranulation of splenic NK cells after culture with RMA-S cells, measured as the externalisation of CD107a, was also reduced by 24-HC, 25-HC, and 27-HC (Fig. 1B). Consistent with this loss of function, exposure to 24-HC, 25-HC, and 27-HC reduced expression of the cytotoxic effector molecules granzyme B and perforin, with the strongest effects observed for 25-HC and 27-HC (Fig. 1C,D; Supplementary Figure 1A,B). The production of IFN-γ cytokine was similarly suppressed by these 24-HC 25-HC, and 27-HC side chain oxysterols (Fig. 1E).

**Figure 1:**
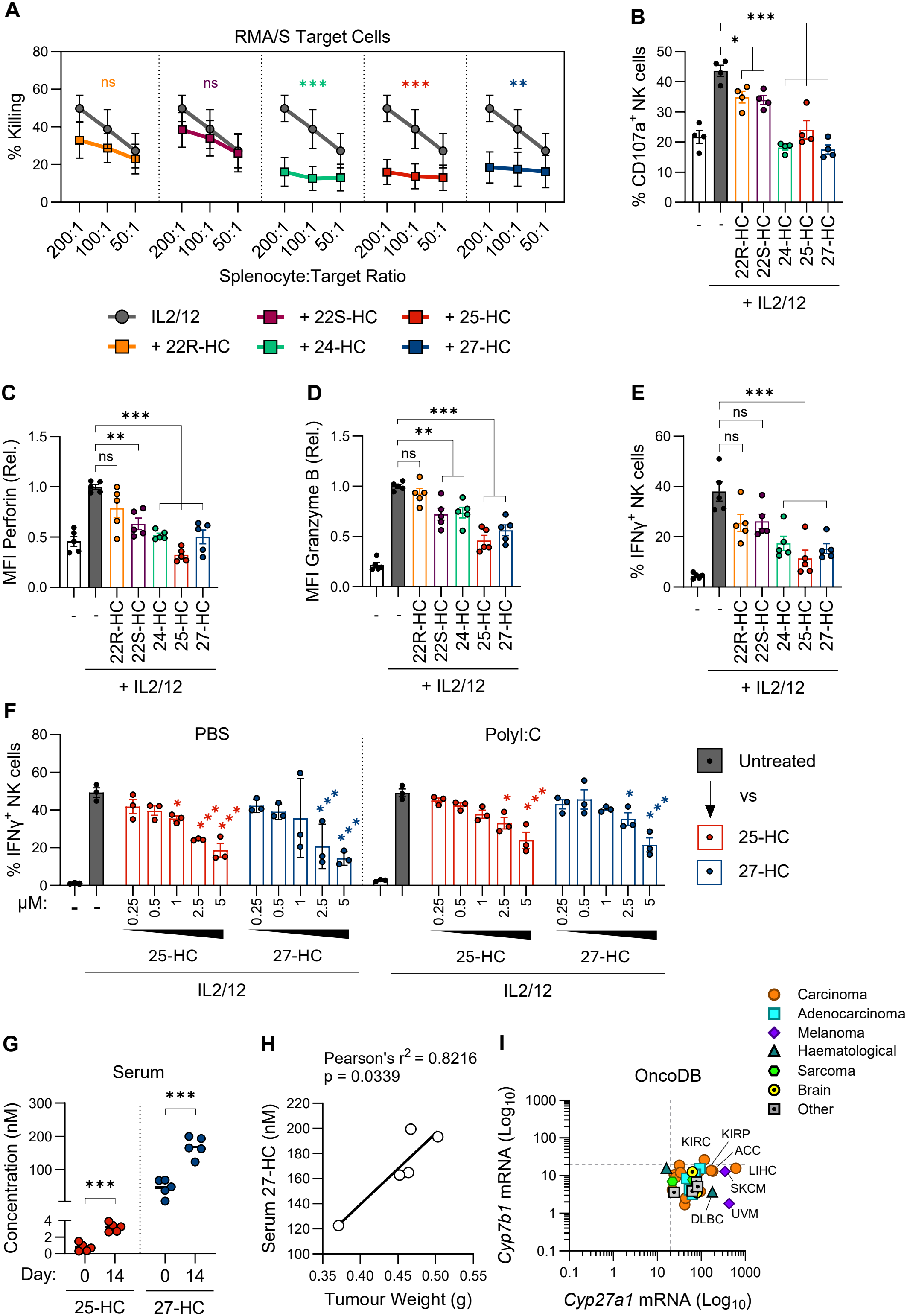
Oxysterol-mediated inhibition of NK cell cytotoxicity. **(A-E)** Splenocytes were stimulated with IL2 (20 ng/mL) and IL12 (10 ng/mL) for 24 h alone, or in the presence of the oxysterols 22R-HC (5 µM), 22S-HC (5 µM), 24-HC (5 µM), 25-HC (2.5 µM) or 27-HC (5 µM) and analysed using flow cytometry. **(A)** Cytotoxicity assay using RMA/S target cells at the splenocyte to target ratios shown. **(B)** Analysis of NK cell degranulation after coculture with RMA-S for 4 h, quantified as the externalisation of CD107a. **(C-E)** The expression of perforin **(C)**, granzyme B **(D)** and IFN-γ production **(E)** is shown. **(F)** Mice were injected intraperitoneally with PBS or Poly(I:C) (200 μg/mouse) and spleens harvested after 18 hours. Processed splenocytes were treated with IL2 (20 ng/mL) and IL12 (10 ng/mL) for 24 h with increasing doses of 25-HC or 27-HC, from 0.25 to 5 μM, and IFN-γ production measured. **(G,H)** LLC cells were injected s.c. and tumours growth was monitored for 14 days. Serum was collected from mice before injection of LLC tumour cells (day 0) and on day 14 for quantification of 25-HC and 27-HC by LC/MS **(G)**. Correlation of serum 27-HC concentration and LLC tumour weight **(H)** on day 14. **(I)** OncoDB has collected data, including RNAseq datasets, for over 10,000 cancer patients. Shape and colour of points correspond to class of cancer. *Cyp27a1* mRNA expression was plotted against *Cyp7b1* mRNA expression for 34 different cancers. Cancers with high *Cyp27a1* to *Cyp7b1* ratios and are highlighted. Data is mean +/- SEM of 3-5 biological replicates from 2 separate experiments **(A-F)** or 5 independent replicates **(G,H)**. Statistical analysis was performed using a two-way ANOVA (A) or a two-way ANOVA with Dunnett’s post-test (F), a one-way ANOVA with Tukey’s post-test (B-E), paired t-tests (G) or a Pearson’s correlation (H). SKCM, Skin Cutaneous Melanoma; UVM, Uveal Melanoma; KIRC, Kidney Renal Clear Cell Carcinoma; KIRP, Kidney Renal Papillary Cell Carcinoma; ACC, Adrenocortical Carcinoma; DLBC, Diffuse Large B-cell Lymphoma; LIHC, Liver Hepatocellular Carcinoma; GBM, Glioblastoma; LGG, Low Grade Glioma. ns, non-significant. *, p<0.05; **, p<0.001; ***, p<0.001.

To determine the concentration range over which oxysterols suppress NK cell function and whether prior activation state influences sensitivity, we performed dose-response analysis using splenic NK cells isolated from mice injected intraperitoneally with PBS or Poly(I:C) mice. Splenic NK cells were then stimulated ex vivo with IL2 and IL12 plus increasing concentration of oxysterols from 0.25 to 5 μM. IFN-γ production was impacted by 25-HC and 27-HC in a dose dependent manner, with significant inhibition measured for naïve NK cells cultured with 1 and 2.5 μM 25-HC and 27-HC, respectively (Fig. 1F). In vivo activated splenic NK cells from Poly(I:C) treated mice also produced less IFN-γ when exposed to 2.5 μM 25-HC or 27-HC (Fig. 1F).

Analysis of NK cell receptor phenotype revealed selective rather than global changes in receptor expression. NK1.1, NKp46 and DNAM-1 were most sensitive to oxysterol exposure, whereas Ly49D expression was largely preserved. More modest reductions were observed for NKG2D and NKG2A (Supplementary Fig. 1C). Thus, oxysterol exposure induces selective remodelling of NK cell receptor phenotype rather than a generalised loss of receptor expression.

To assess whether these oxysterols are present in tumour-associated contexts, we first analysed the expression of oxysterol-metabolising enzymes in Lewis lung carcinoma (LLC) cells. Transcripts for Ch25h and Cyp27a1, enzymes that generate 25-HC and 27-HC respectively, were detected, whereas mRNA for C*yp7b1*, which metabolises 25-HC and 27-HC, was not expressed (Supplementary Figure 1D). Notably, Cyp27a1 mRNA expression was relatively high, suggesting potential for 27-HC accumulation; CYP27A1 protein expression was also confirmed by flow cytometry (Supplementary Figure 1E). We next quantified systemic oxysterol levels in tumour-bearing mice. Subcutaneous implantation of LLC cells resulted in significant increases in circulating 25-HC and 27-HC after 14 days (Fig. 1G). Circulating 27-HC was substantially elevated relative to 25-HC and positively correlated with tumour burden (Fig. 1H). Importantly, circulating oxysterol concentrations may substantially underestimate local concentrations encountered within restricted tumour microenvironments, where cellular production, impaired metabolism and limited diffusion could promote accumulation.

To assess which tumours are likely to generate or metabolise oxysterols, we analysed RNA-seq datasets from >10,000 patients available through the OncoDB cancer transcriptomic database, comparing expression of CYP27A1 and CH25H, 27-HC and 25-HC generating enzymes, respectively, and CYP7B1, the 27-HC and 25-HC depleting enzyme, across multiple tumour types. These data showed that *CYP27A1* expression was consistently higher than *CYP7B1* across multiple cancer types, whereas *CH25H* expression remained low within malignant cells (Fig. 1I, Supplementary Fig. 1F). These findings indicate that certain tumour environments are permissive for accumulation of immunosuppressive oxysterols, particularly 27-HC. Together, these findings demonstrate that side-chain oxidised oxysterols suppress NK cell effector function across a concentration range consistent with reported and proposed tumour-associated oxysterol levels. Combined with evidence of increased oxysterol abundance in tumour-bearing mice and transcriptional signatures favouring oxysterol accumulation in human cancers, these data support a role for oxysterol-mediated suppression of NK cell immunity within tumour microenvironments.

### 27-HC inhibits SREBP-dependent NK cell metabolism

To determine whether oxysterol-mediated suppression extended to metabolic processes, we examined protein synthesis across in splenic NK cells exposed to increasing doses of 25-HC and 27-HC as described in Figure 1. Protein synthesis, measured by O-propargyl-puromycin (OPP) incorporation into newly synthesised peptides, was measured in in cytokine-stimulated NK cells from PBS- and Poly(I:C)-treated mice and rates were sensitive to both oxysterols, at 1 and 2.5 μM of 25-HC and 27-HC, respectively (Fig. 2A).

**Figure 2:**
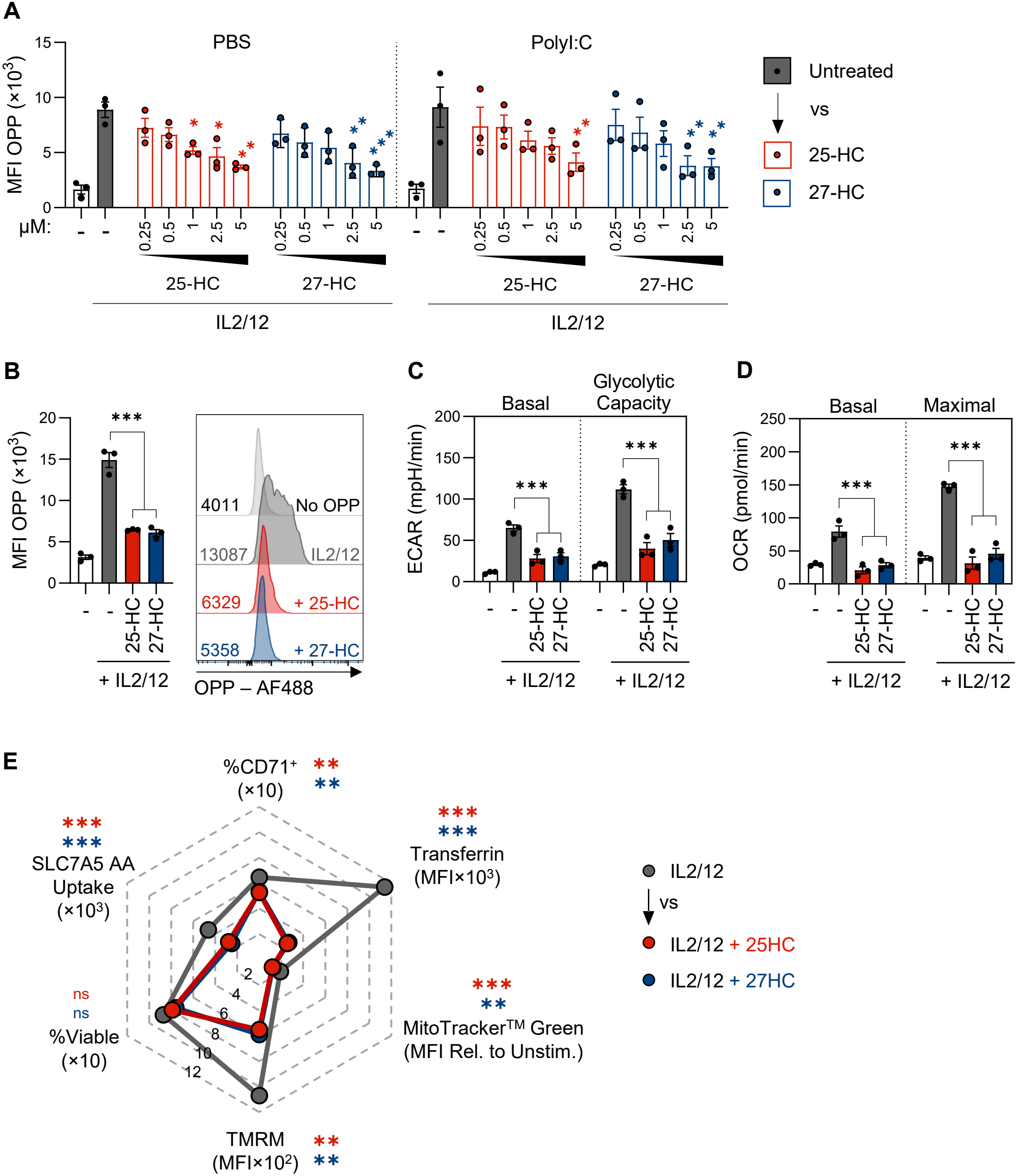
27-HC inhibits SREBP-dependent NK cell metabolism. **(A)** Mice were injected intraperitoneally with PBS or Poly(I:C) (200 μg/mouse) and spleens harvested after 18 hours. Processed splenocytes were treated with IL2 (20 ng/mL) and IL12 (10 ng/mL) for 18 h with increasing doses of 25-HC or 27-HC, from 0.25 to 5 μM. O-propargyl puromycin (OPP) (20 µM) incorporation into newly synthesized protein by NK cells was measured by flow cytometry. **(B-G)** Cultured IL15-expanded NK cells were stimulated with IL2 (20 ng/mL) and IL12 (10 ng/mL) for 18 h in the presence or absence of 25-HC (2.5 µM), 27-HC (5 µM) for 18 h. Unstimulated NK cells were maintained in low dose IL15 (5 ng/mL). **(B)** OPP (20 µM) incorporation into protein by cultured NK cells was measured by flow cytometry. **(C,D)** Extracellular acidification rate (ECAR) was used as a measure of glycolysis and oxygen consumption rate (OCR) was used as a measure of OXPHOS and were measured using Seahorse metabolic flux analysis. Glycolytic capacity was measured after the addition of inhibitors of OXPHOS; maximum respiration was measured after the addition of the mitochondrial uncoupler. **(E)** Radar plots summarising mean data for CD71 expression, transferrin-AF647 (5 µg/mL) uptake, SLC7A5-mediated amino acid uptake (kynurenine (200 µM) uptake), mitochondrial mass (MitoTracker™ Green) and mitochondrial polarisation (TMRM) and NK cell viability (Zombie™ NIR), all measured using flow cytometry. Data is representative (B) or mean (G) or mean ± SEM of 3-5 biological replicates (A-D), across 2 (A) or 3 (B,C,D) independent experiments. Radar plots show mean of 4 biological replicates. Statistical analysis was performed using a two-way ANOVA with Dunnett’s post-test (A) or Tukey’s post-test (C-D), or a one-way ANOVA with Tukey’s post-test (B,E). ns, non-significant. *, p<0.05; **, p<0.001; ***, p<0.001.

Previous research showed that 25-HC inhibits energy metabolism in NK cells by preventing the activation of SREBP transcription factors^5^, but this has not been shown for 27-HC. To directly assess metabolic pathways not readily measurable in freshly isolated splenic NK cells, IL15-expanded NK cells were stimulated with IL2 and IL12 in the presence of 25-HC or 27-HC. Consistent with the dose-response data obtained in freshly isolated splenic NK cells, both 25-HC and 27-HC suppressed cytokine-induced protein synthesis, glycolysis and oxidative phosphorylation in IL15-expanded NK cells (Fig. 2B-D). Mitochondrial mass and membrane potential were also decreased in 25-HC and 27-HC exposed IL15-expanded NK cells (Fig. 2E, Supplementary Fig. 2A,B). Consistent with these findings 27-HC suppressed the cytokine induction of canonical SREBP target genes in IL15 expanded NK cells to levels that were comparable to unstimulated NK cells (Supplementary Fig. 2C).

Iron acquisition has been shown to be important for NK cell responses to retrovirus^28^. The rate of CD71 expression and associated transferrin-iron uptake was measured in cytokine stimulated IL15-expanded NK cells and was inhibited by both 25-HC and 27-HC (Fig. 2E, Supplementary Fig. 2D,E). Both 25-HC and 27-HC also inhibited SLC7A5-mediated large neutral amino acid uptake, but did not affect NK cell viability (Fig. 2E, Supplementary Figure 2F,G). Importantly, 25-HC and 27-HC mediated activation of LXR signalling was not required for the inhibition of NK cell cytotoxicity, as the LXR specific agonist GW-3965 had no impact on NK cell specific killing of RMA-S tumour cells (Supplementary Figure 2H). Collectively, these data demonstrate that both 25-HC and 27-HC suppress cytokine-induced SREBP target gene expression and metabolic responses in activated NK cells.

### Oxysterols acutely impair cytotoxicity independently of metabolic reprogramming

To model activated NK cells encountering oxysterol-rich tumour microenvironments, IL15-expanded NK cells were stimulated with IL2 and IL12 for 24 h prior to exposure to 25-HC or 27-HC for either 4 h or 18 h (Fig. 3A). Despite prior cytokine activation, exposure to oxysterols significantly reduced NK cell cytotoxicity at both 4 h and 18h (Fig. 3B). However, the underlying mechanisms differed between short (4 h) and long (18 h) oxysterol exposure. After 18 h exposure, oxysterol treatment was associated with decreased expression of perforin and IFN-γ, whereas granzyme B expression remained largely unchanged (Fig. 3C-F). In contrast, acute 4 h exposure to 25-HC or 27-HC impaired cytotoxicity without affecting perforin, granzyme B, or IFN-γ expression (Fig. 3C-F).

**Figure 3:**
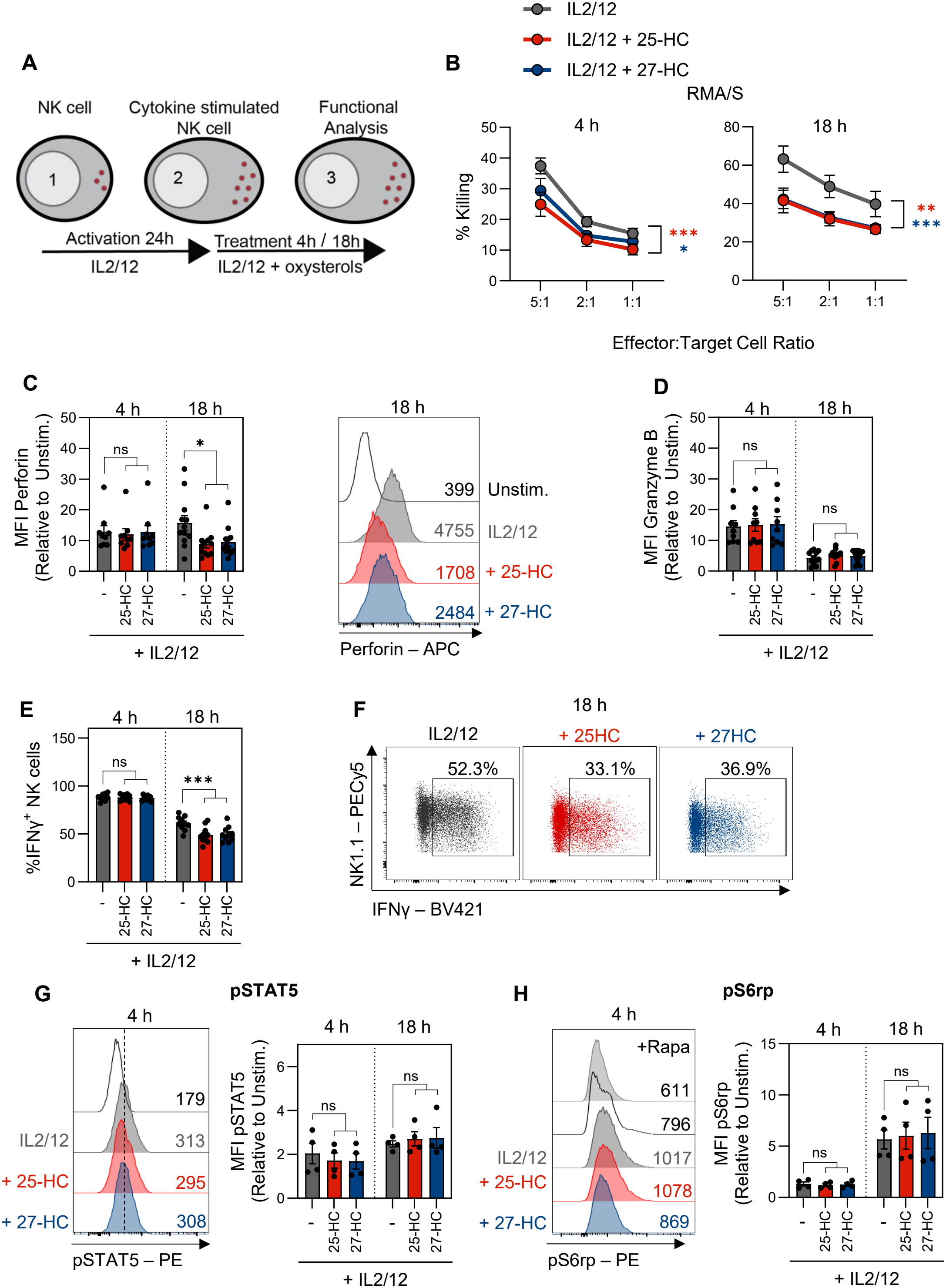
25-HC or 27-HC suppress cytotoxic function in post-activated NK cells. **(A)** Schematic of experimental procedure. **(B-H)** Cultured IL15-expanded NK cells were stimulated with IL2 (20 ng/mL) and IL12 (10 ng/mL) for 24 h before treatment with 25-HC (2.5 µM) or 27-HC (5 µM) for a further 4 h or 18 h. Unstimulated NK cells were maintained in low dose IL15 (5 ng/mL). **(B)** NK cell cytotoxicity assay using RMA/S target cells at the ratios shown. **(C-F)** The expression of perforin **(C)** granzyme B **(D)** and the production of IFN-γ **(E,F)**. Phosphorylation of STAT5 **(G)** and S6rp **(H)** were measured by flow cytometry. NK cells were treated with rapamycin (20 nM) for 30 mins prior to staining as a negative control for phosphorylation of S6rp **(H)**. Data is representative (C,F,G,H) or mean ± SEM (B,C,D,E,G,H) of 4-9 biological replicates across 2 (B,G,H) or 4 (C-F) independent experiments. Statistical analysis was performed using a two-way ANOVA with Tukey’s post-test (B-E,G,H). ns, non-significant. *, p<0.05; **, p<0.001; ***, p<0.001.

We next assessed whether the defect in cytotoxicity following acute oxysterol exposure was associated with alterations in cytokine-responsive signalling pathways that sustain activated NK cells. NK cells remained continuously cultured in IL2 and IL12 throughout the experiment and were not re-stimulated immediately prior to phospho-flow analysis. Neither phosphorylation of STAT5 nor phosphorylation of the mTORC1 downstream target S6 ribosomal protein was altered following 4 h or 18 h oxysterol exposure (Fig. 3G,H).

These findings show that 25-HC and 27-HC impair NK cell cytotoxic function before detectable changes in NK cell effector molecule expression and without affecting proximal cytokine signalling. Together, these observations reveal a temporal separation between the earliest functional effects of oxysterol exposure and subsequent alterations in effector molecule expression.

### Oxysterols impair metabolic function in post-activated NK cells in a time-dependent manner

We next investigated how oxysterol exposure affects metabolic responses in previously activated NK cells. To address this, NK cells were activated with IL2 and IL12, then exposed to 25-HC or 27-HC for 4 h or 18 h (Fig. 4A). Expression of canonical SREBP target genes was reduced following exposure to 25-HC or 27-HC at both 4 h and 18 h (Fig. 4B). Despite this, metabolic parameters were only affected after longer oxysterol exposure. At 4 h, only modest alterations were observed in most metabolic parameters assessed. Mitochondrial mass, membrane potential and protein synthesis remained largely unchanged, while transferrin uptake was reduced. In contrast, CD71 expression was increased at this early time point, suggesting compensatory remodelling of iron-acquisition pathways in response to oxysterol exposure (Fig. 4C,D; Supplementary Figure 3A-F).

**Figure 4:**
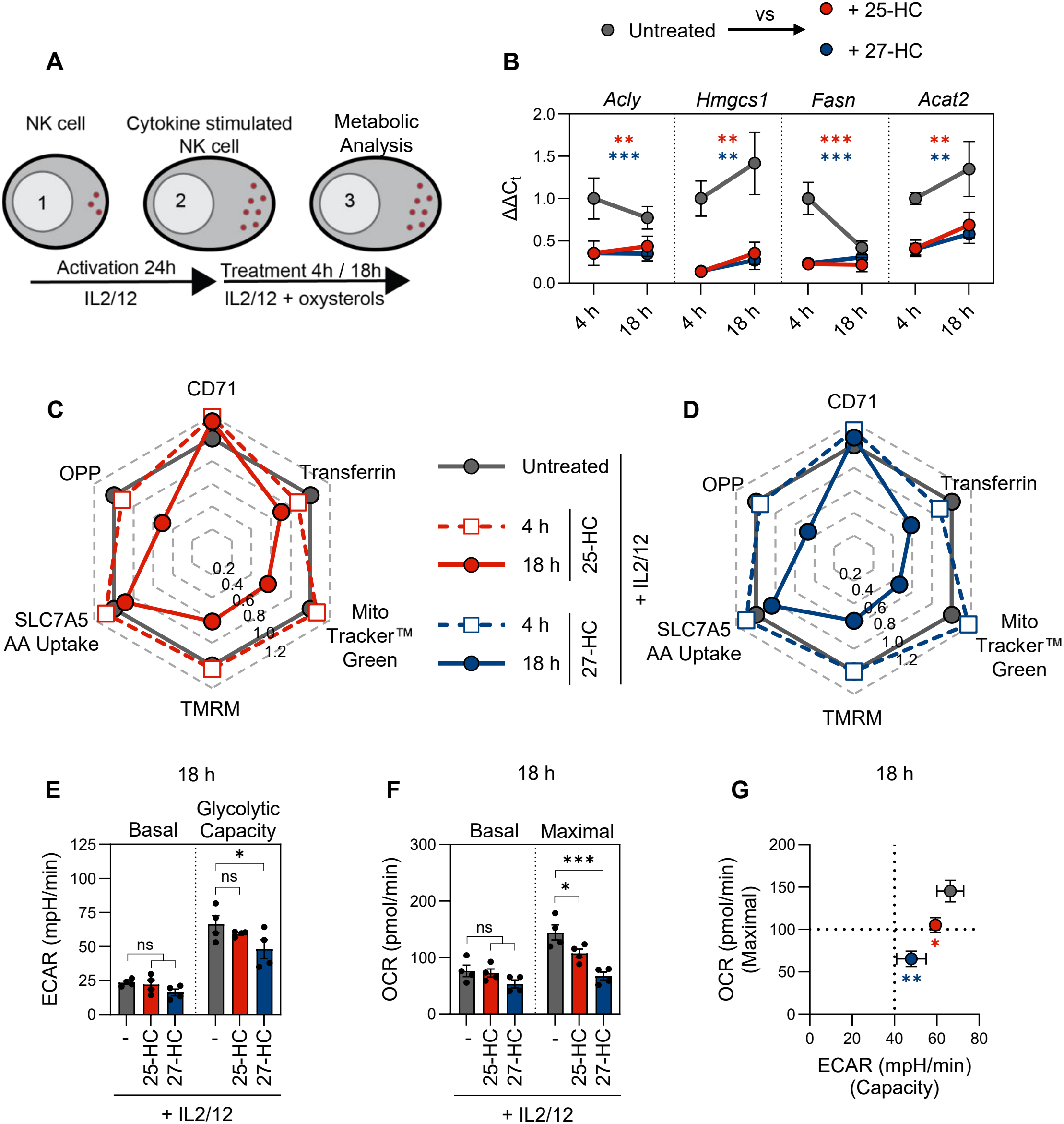
25-HC or 27-HC inhibit the metabolism of post-activated NK cells. **(A)** Schematic of experimental procedure. **(B-G)** Cultured IL15-expanded NK cells were stimulated with IL2 (20 ng/mL) and IL12 (10 ng/mL) for 24 h before treatment with 25-HC (2.5 µM) or 27-HC (5 µM) for an additional 4 h or 18 h. Unstimulated NK cells were maintained in low dose IL15 (5 ng/mL). **(B)** *Acly*, *Hmgcs1* and *Acat2* mRNA expression was measured by RT-qPCR. Data shown is ΔΔC_t_ relative to *Gapdh*, *Hprt* and *Rplp0* housekeeping genes. Radar plots showing CD71 expression, transferrin-AF647 (5 µg/mL) uptake, mitochondrial mass (MitoTracker Green) and polarisation (TMRM), SLC7A5-mediated amino acid uptake (kynurenine (200 μM) uptake), O-propargyl puromycin (OPP) (20 µM) incorporation into new peptides, were measured by flow cytometry **(C,D)**. Extracellular acidification rate (ECAR) was used as a measure of glycolysis and oxygen consumption rate (OCR) was used as a measure of OXPHOS and were measured using Seahorse metabolic flux analysis **(E-G)**. Data is mean (C,D) or mean ± SEM (B,E-G) of 4 biological replicated across 2 independent experiments. Statistical analysis was performed using a two-way ANOVA with Tukey’s post-test. Acly, ATP citrate lyase; Hmgcs1, 3-hydroxy-3-methylglutaryl-CoA synthase 1; Acat2, acetyl-CoA acetyltransferase 2; Rplp0, ribosomal protein lateral stalk subunit P0. ns, non-significant. *, p<0.05; **, p<0.001; ***, p<0.001.

In contrast, exposure to 25-HC or 27-HC for 18 h resulted in a broad suppression of metabolic function. Multiple parameters, including mitochondrial activity, nutrient uptake, and protein synthesis, were reduced following 18 h exposure to 25-HC or 27-HC, but did not affect NK cell viability (Fig. 4C,D; Supplementary Figure 3A-G). Metabolic flux analysis showed that basal glycolysis and respiration were largely maintained in 18 h 25-HC and 27-HC exposed NK cells, whereas maximal respiratory capacity was reduced, particularly following 27-HC treatment (Fig. 4E-G). These findings indicate that, although oxysterol exposure suppresses SREBP target gene expression after just 4 h, measurable defects in metabolic function only emerge at later time points, after 18 h exposure to 25-HC or 27-HC.

These findings indicate that, although oxysterol exposure rapidly suppresses SREBP target gene expression, broad metabolic suppression does not emerge immediately. Together with the rapid inhibition of cytotoxicity observed within 4 h, these observations reveal a temporal separation between early functional impairment and later widespread metabolic dysfunction.

### Acute oxysterol exposure disrupts membrane order and impairs NK cell motility

Given that oxysterols rapidly impaired cytotoxicity in post-activated NK cells before broader metabolic dysfunction became apparent, we next investigated whether early functional defects were associated with alterations in cell behaviour and membrane organisation. To assess NK cell motility, post-activated NK cells were exposed to 25-HC or 27-HC for 4 h and tracked by live-cell imaging.

Acute exposure to oxysterols altered NK cell migratory behaviour, with reductions observed in NK cell displacement following 25-HC treatment, while 27-HC produced more modest effects (Fig. 5A-C). Consistent with impaired movement, directed migration towards CCL2 was also reduced following exposure to 25-HC or 27-HC (Fig. 5D). We next examined NK cell morphology and polarisation. Post-activated NK cells typically exhibited a polarised morphology; however, 4 h exposure to 25-HC increased cell roundness and circularity, indicating reduced polarisation, whereas 27-HC had a more modest effect at this early time point (Fig. 5E,F). Prolonged exposure (18 h) to either oxysterol resulted in a pronounced loss of polarisation (Supplementary Figure 4A,B).

**Figure 5:**
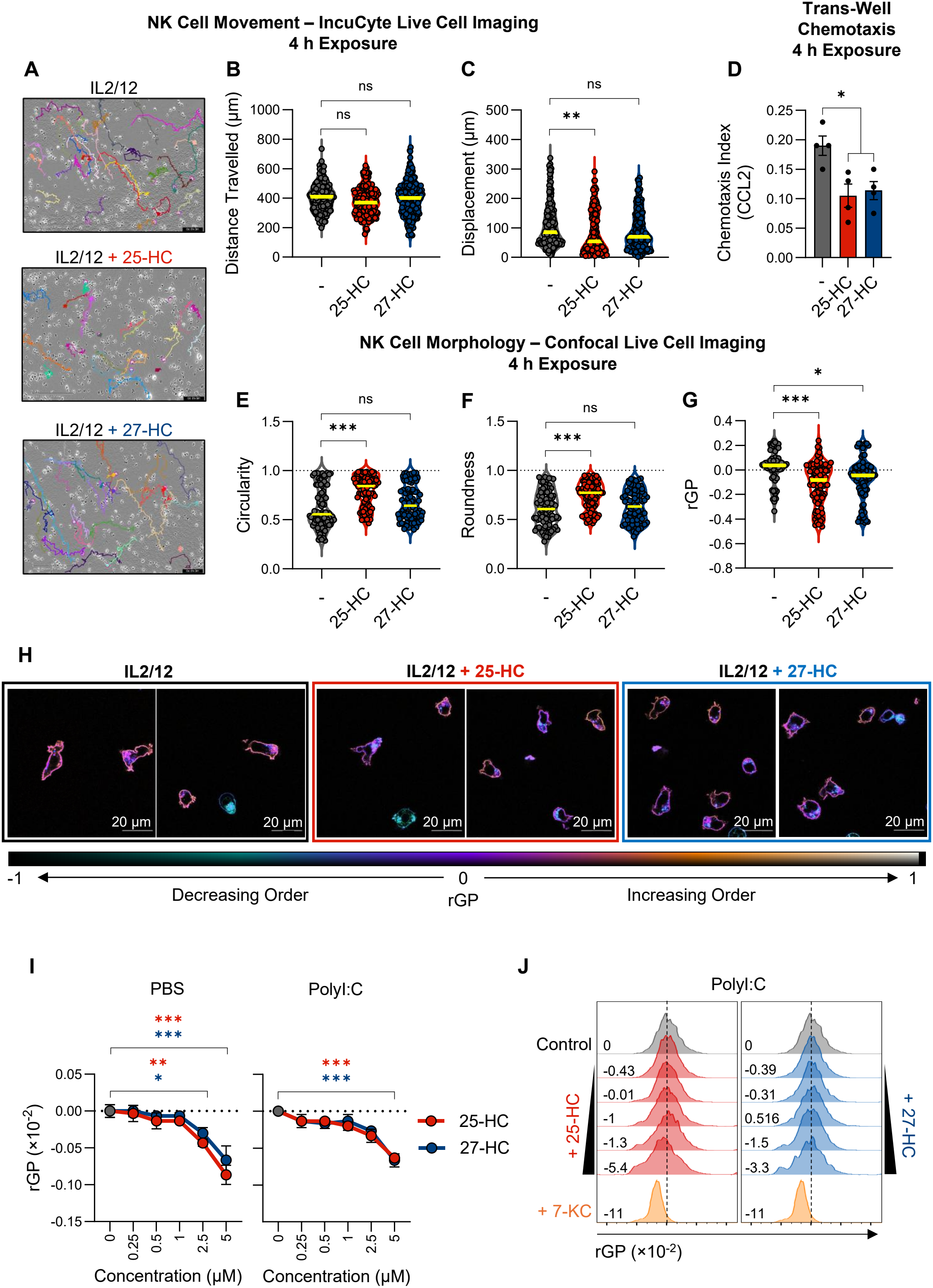
Acute 25-HC or 27-HC exposure disrupts plasma membrane order. **(A-H)** Cultured IL15-expanded NK cells were stimulated with IL2 (20 ng/mL) and IL12 (10 ng/mL) for 24 h before treatment with 25-HC (2.5 µM), 27-HC (5 µM) or 7-KC (10 µM) for an additional 4 h **(A-H)** or 18 h. Unstimulated NK cells were maintained in low dose IL15 (5 ng/mL). **(A-C)** NK cell movement was measured using IncuCyte live cell imaging for 4 h. Representative of NK cell tracks **(A)** and quantified displacement **(B)** or distance travelled **(C)** is shown. NK cell chemotaxis across a 5 µm membrane pore in response to CCL2 (100 ng/mL) was measured **(D)**. NK cell morphology and plasma membrane structure was assessed using confocal live cell imaging **(E-H)**. NK cell roundness **(E)** and circularity **(F)** were measured as an indicator of NK cell plasma membrane polarisation. **(G-H)** Ratiometric generalised polarisation (rGP) of Di-4-ANEPPDHQ was used as an indicator of plasma membrane order**. (I,J)** Mice were injected intraperitoneally with PBS or Poly(I:C) (200 µg/mouse) and spleens harvested after 18 hours. Processed splenocytes were treated with IL2 (20 ng/mL) and IL12 (10 ng/mL) for 18 h with increasing doses of 25-HC or 27-HC, from 0.25 to 5 μM. Ratiometric generalised polarisation (rGP) of Di-4-ANEPPDHQ was measured by flow cytometry. Data is representative (A,H,J), or mean +/- SEM (D,I), or individual cells with median shown (B,C,E,F,G), of 154 cells (A-C), >70 cells (E-H), or 3-4 biological replicates (D,I), across 2 (D,I) or 3 (A-C, E-G) independent experiments. Statistical analysis was performed using mixed effect analysis (B,C,E,F,G), ANOVA with Tukey’s post-test (D,I). ns, non-significant. *, p<0.05; **, p<0.001; ***, p<0.001.

Plasma membrane order was assessed using the environmentally sensitive fluorescent dye Di-4-ANEPPDHQ, which reports membrane lipid packing through ratiometric shifts in fluorescence emission. The resulting generalised polarisation (GP) value provides a quantitative measure of membrane order, with higher values corresponding to more ordered membranes. To determine oxysterol exposure resulted in altered membrane organisation, we stained NK cells with Di-4-ANEPPDHQ and calculated relative GP values (rGP) using a previously described formula (Supplementary Figure 4C). Acute exposure to 25-HC or 27-HC for 4 h significantly reduced membrane order, as quantified by decreased generalised polarisation (Fig. 5G,H). This disordering effect was also observed in post-activated NK cell following 18 h exposure to 25-HC or 27-HC (Supplementary Figure 4D,E). To define the concentration range over which oxysterols alter membrane organisation, membrane order was assessed across a broader dose range in splenic NK cells isolated from PBS- and Poly(I:C)-treated mice. Dose dependent reductions in plasma membrane order were observed for splenic NK cells following ex vivo cytokine activation in the presence of 25-HC or 27-HC. Splenic NK cells from PBS treated mice showed significantly reduced membrane order at 2.5 μM 25-HC and 27-HC, whereas 5 μM was required to significantly affect membrane order in splenic NK cells from Poly(I:C) mice (Fig. 5I,J). 7-ketocholesterol (7-KC) was used as a positive control due to its known membrane disordering properties in NK cells^29^.

Together, these findings show that oxysterols rapidly disrupt plasma membrane organisation and affect NK cell motility and polarisation. These early changes in membrane properties and cell behaviour coincide with the acute loss of cytotoxic function and identify membrane organisation, motility and polarisation as cellular processes that are altered during the earliest stages of oxysterol exposure. While these observations establish that membrane organisation, motility and polarisation are rapidly altered by oxysterol exposure, the extent to which each of these processes contributes to the functional phenotype remains to be determined.

### Oxysterols suppress human NK cell cytotoxicity and metabolic fitness, while CYP7B1 restores function

To determine whether oxysterol-mediated suppression extends to primary human NK cells, peripheral blood NK cells were stimulated in the presence or absence of 25-HC. Consistent with our previous report that 25-HC suppresses IFN-γ production in human NK cells, 25-HC reduced granzyme B expression and impaired cytotoxicity against K562 target cells following cytokine stimulation (Supplementary Fig. 5A,B). These findings indicate that oxysterol-mediated suppression is conserved in primary human NK cells.

We next examined the effects of 25-HC and 27-HC in the NK-92 cell line^30^. NK-92 cells are widely used as a model of human NK cell function and are currently being evaluated in clinical trials for cancer immunotherapy. Exposure to 25-HC or 27-HC for 18 h reduced NK-92 cytotoxicity against K562 target cells in a dose-dependent manner (Supplementary Fig. 6C). Live-cell imaging confirmed that oxysterols impair the kinetics of NK-92-mediated killing, with a reduced rate of target cell elimination observed following exposure to 25-HC or 27-HC (Fig. 6A-D).This inhibitory effect was observed across independent NK-92 clones, indicating that oxysterol-mediated inhibition of cytotoxic function is conserved in human NK cells (Supplementary Fig. 6D). 25-HC and 27-HC did not affect granzyme B expression or NK-92 cell viability (Supplementary Fig. 6E,F). To investigate potential mechanisms, we performed quantitative proteomic analysis of NK-92 cells following 18 h 25-HC exposure. The abundance of cytotoxic proteins including granzymes and perforin were unchanged in 25-HC treated NK-92 cells (Supplementary Fig. 6G). However, a limited subset of proteins were reduced, most notably multiple components of sterol biosynthesis pathways, consistent with 25-HC mediated suppression of SREBP target genes (Fig. 6E). In addition, pharmacological inhibition of SREBP activation using PF-429242 did not impair NK-92 cytotoxicity under the conditions tested (Fig. 6F). Given that PF-429242 is a well-established inhibitor of SREBP activation, these data suggest that additional oxysterol-sensitive pathways may contribute to the functional phenotype observed following oxysterol exposure. Consistent with inhibition of SREBP activation, NK-92 cells treated with 25-HC or 27-HC had reduced maximal respiratory capacity in NK-92 cells, though only 25-HC inhibited basal mitochondrial rates (Fig. 6G, H). Mitochondrial mass and membrane potential was not affected by either oxysterol species (Supplementary Fig. 6H,I). Notably, suppression of cytotoxicity was detectable at oxysterol concentrations that produced only modest effects on OCR. While reductions in maximal respiratory capacity became more pronounced at higher concentrations, these findings suggest that changes in oxidative metabolism alone are unlikely to fully account for the loss of cytotoxic function. In parallel experiments, 25-HC and 27-HC treatment reduced plasma membrane order in NK-92 cells (Fig. 6I,J), consistent with observations in primary murine NK cells.

**Figure 6:**
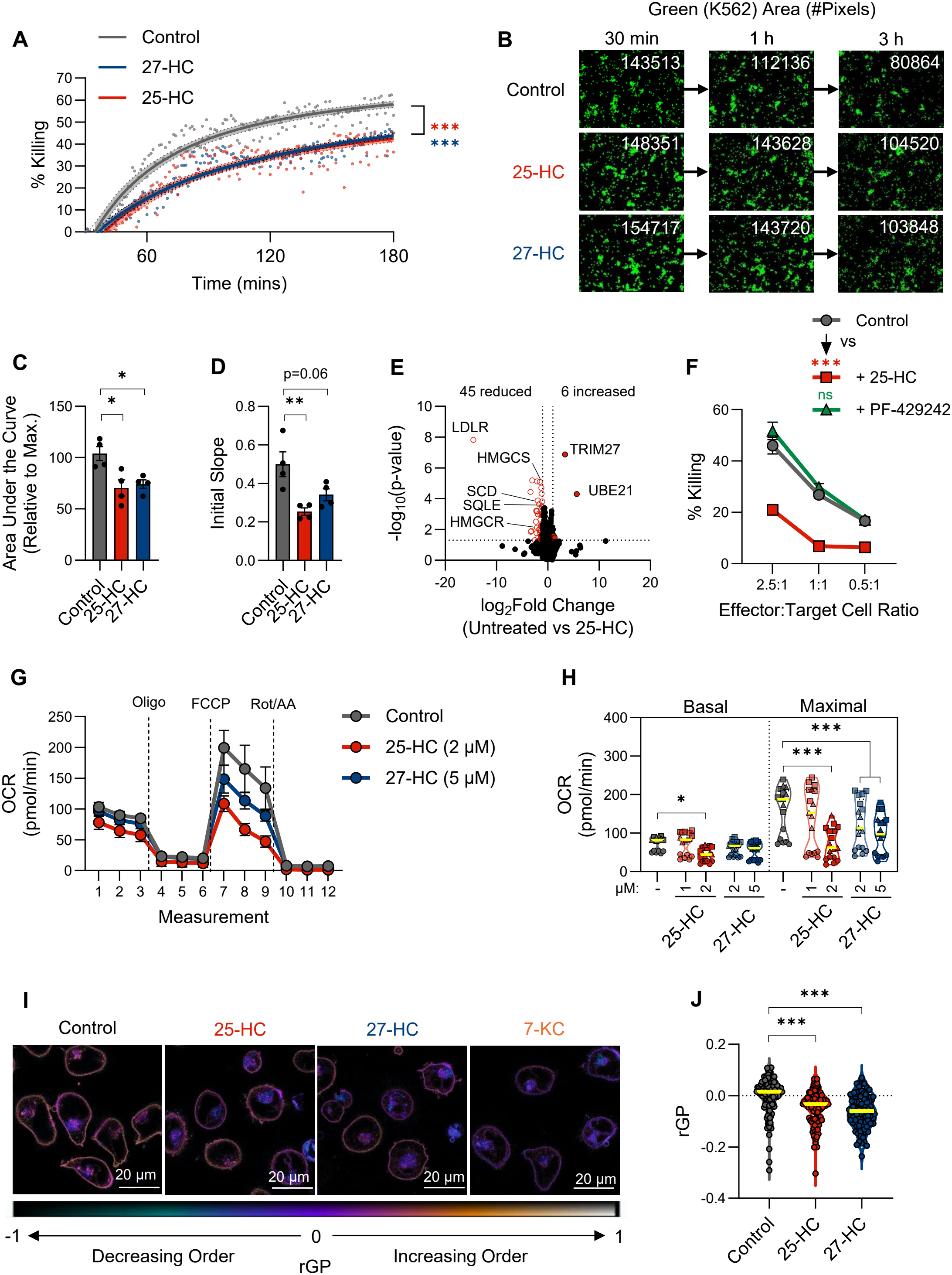
Oxysterols inhibit cytotoxicity and OXPHOS in human NK-92 cells. **(A-D)** NK-92 (CLR-2408) cells were cultured in the presence or absence of 25-HC or 27-HC at the indicated concentrations for 18 h. NK-92 cytotoxicity against K562 target cells was measured using IncuCyte live cell imaging at a 1:1 effector:target cell ratio. Killing is shown over time using non-linear regression analysis **(A).** Representative images of calcein AM loaded K563 target cells **(B)**. Killing kinetics were measured using area under the curve **(C)** or the initial slope **(D).** Volcano plot shows proteins that are significantly reduced or increased in the presence of 25-HC **(E).** NK-92 (CLR-2408) cells were cultured with 25-HC (2 µM) or PF429242 (10 µM) for 18 h before their cytotoxicity against K562 target cells was measured **(F)** at the ratios shown. **(G-J)** NK-92 (CLR-2408) cells were cultured in the presence or absence of 25-HC and 27-HC at the indicated concentrations for 18 h. Oxygen consumption rate (OCR) was used as a measure of OXPHOS and was measured using Seahorse metabolic flux analysis **(G,H)**. Ratiometric generalised polarisation (rGP) of Di-4-ANEPPDHQ was measured by confocal microscopy, as an indicator of plasma membrane order **(I,J)**. Data is representative (A,B,I) or mean ± SEM (C,D,F,G), individual replicates plus the median (H) of 17 replicates (H) across 3-4 independent experiments. Data was analysed using mixed effect analysis (H,J) or parametric or non-parametric ANOVA (C,D,F) as appropriate and a Dunn’s or Tukey post-test. ns, non-significant. *, p<0.05; **, p<0.001; ***, p<0.001.

We next tested whether enhancing oxysterol metabolism could restore NK cell function. To this end, NK-92 cells were engineered to express the oxysterol-metabolising enzyme CYP7B1 (Fig. 7A, Supplementary Figure 7A-D). CYP7B1-expressing cells converted 25-HC and 27-HC to 7α-hydroxylated metabolites (Fig. 7B,C; Supplementary Figure 7E), confirming enzymatic activity, without impacting NK-92 cell growth or viability (Supplementary Figure 7F). All data were confirmed in multiple CYP7B1-expressing NK-92 clones (Supplementary Figure 7B-G). However, despite CYP7B1 activity, 25-HC and 27-HC inhibited OXPHOS and plasma membrane order comparably in wildtype (WT) and CYP7B1 overexpressing NK-92 cell (Fig. D-G). Nevertheless, when it came to cytotoxic killing of K652 cells, strikingly, CYP7B1 expression restored NK-92 cytotoxicity in the presence of 25-HC or 27-HC (Fig. 7H-J; Supplementary Figure 7G). Data from standard calcein AM release and live cell imaging cytotoxicity assays show that the addition of 25-HC or 27-HC for 18 h had no impact upon the efficiency of NK-92-CYP7B1 mediated killing of tumour target cells (Fig. 7H; Supplementary Figure 7G). Killing was quantified using area under the curve and initial rate measurements (Fig. 7I,J).

**Figure 7:**
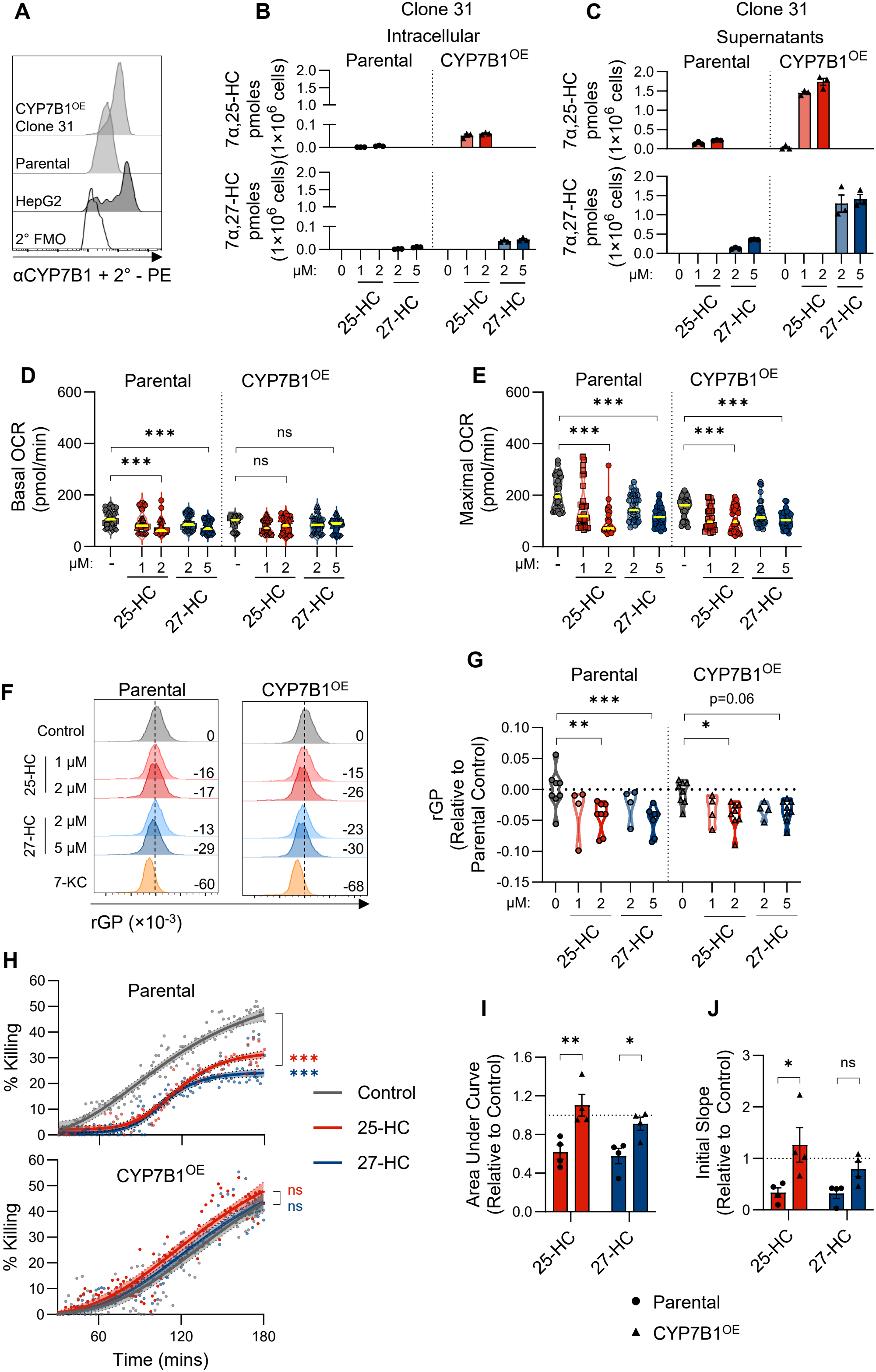
25-HC or 27-HC reduce NK-92 membrane order and inhibit cytotoxicity. **(A)** Expression of CYP7B1 in WT-NK-92 and CYP7B1 overexpression (OE) NK-92 cells measured by flow cytometry. HepG2 cells were used as a positive control. **(B-G)** WT-NK-92 and CYP7B1^OE^-NK-92 cells were cultured in the presence or absence of 25-HC (5 µM) or 27-HC (5 µM) for 18 h. 7α-27-HC and 7α-25-HC levels in the cells and supernatants were quantified using LC-MS analysis **(B,C).** OXPHOS was measured as oxygen consumption rates (OCR) and basal and maximal OXPHOS rates calculated **(D,E)**. Ratiometric generalised polarisation (rGP) of Di-4-ANEPPDHQ was used as an indicator of plasma membrane order and was measured flow cytometry **(F,G).** NK-92 cytotoxicity against K562 target cells was measured using IncuCyte live cell imaging at a 1:1 effector:target cell ratio. Killing was quantified as a decrease in confluence of fluorescent labelled K562 target cells over time. Killing is shown over time using non-linear regression analysis **(H)**. Killing kinetics were measured using area under the curve **(I)** or the initial slope **(J)**. Data is representative (A,F,H), and mean ± SEM (B,C,I,J), individual replicates and the median (D,E,G) of 8 (D,E) or 4-8 (G) replicates from 3-6 independent experiments. Data was analysed using mixed effect analysis (D,E), parametric or non-parametric ANOVA (G,I,J) as appropriate and a Tukey or Šidák’s post-test. ns, non-significant. *, p<0.05; **, p<0.001; ***, p<0.001.

Taken together, these findings demonstrate that oxysterols suppress cytotoxic function in human NK cells and that enhancing intracellular oxysterol metabolism is sufficient to restore cytotoxicity in a clinically relevant NK cell model. These results highlight oxysterol metabolism as a potential target for improving NK cell-based immunotherapies in oxysterol-rich tumour environments.

## Discussion

Here, we identify temporally distinct early and late cellular responses to oxysterol exposure in NK cells. Acute exposure rapidly alters membrane organisation and affects NK cell motility and polarisation, coinciding with early loss of cytotoxic function. In contrast, prolonged exposure leads to suppression of SREBP-dependent metabolic pathways and reduced effector molecule expression. These findings reveal a temporal separation between early functional inhibition and later metabolic reprogramming. We identify multiple side-chain-oxidised oxysterols, including 24-HC, 25-HC and 27-HC, as potent inhibitors of NK cell function. These species share the ability to alter membrane organisation, in contrast to oxysterols modified on the sterol nucleus, which have distinct biophysical properties^31,32^. In parallel, 25-HC and 27-HC suppress SREBP signalling, and we extend previous work by identifying 27-HC as a regulator of SREBP activity in NK cells^33,34^. While 24-HC also strongly inhibits NK cell cytotoxicity, whether it directly modulates SREBP signalling in this context remains to be determined. In addition, exposure to 25-HC and 27-HC reduced SLC7A5-mediated amino-acid transport, measured using kynurenine uptake^23^, as well as transferrin-iron uptake, suggesting suppression of nutrient-acquisition pathways that support NK cell activation and metabolism.

In addition to regulating SREBP, both 25-HC and 27-HC are established ligands of LXR, which regulate cholesterol homeostasis, lipid metabolism and membrane composition. Although synthetic activation of LXR using GW-3965 had no impact on NK-92 cytotoxicity, we cannot exclude contributions from LXR-dependent pathways in the context of oxysterol exposure. Likewise, the impact of oxysterols on fatty-acid metabolism, cellular lipid composition and specific membrane microdomains remains to be determined.

The experimental design, in which NK cells were activated overnight before exposure to oxysterols for a further 4 h or 18 h, was intended to model activated NK cells encountering oxysterols within tumour tissues rather than naïve NK cell activation. Consistent with the generality of the phenomenon, inhibitory effects were also observed under cytokine stimulation conditions in freshly isolated naïve NK cells or NK cells activated in vivo after Poly(I:C) injection.

Our data demonstrate that metabolic disruption is not sufficient to explain the early loss of cytotoxicity. Although SREBP target gene expression is reduced rapidly, measurable changes in metabolic function emerge only at later time points. In contrast, alterations in membrane order, cell motility and polarisation occur within hours of oxysterol exposure. These findings reveal that alterations in membrane organisation occur early after oxysterol exposure, whereas broader metabolic defects become more apparent at later timepoints. The precise causal relationship between these processes remains to be determined. Although IL15-expanded NK cells provide a tractable system for mechanistic studies, we observed similar, dose dependent inhibitory effects in freshly isolated NK cells subjected to cytokine stimulation ex vivo. Importantly, dose-response studies revealed significant effects at low micromolar concentrations, supporting the potential relevance of oxysterol-mediated suppression within oxysterol-rich tumour microenvironments. Indeed, Xaio et al. documented 15 pmol/mg of 25-HC in murine MC38 tumour tissue, which converts approximately to 15 μM 25-HC^35^.

Mechanistically, oxysterols are well positioned to alter membrane structure. Unlike cholesterol, which stabilises ordered membrane domains, oxysterols can disrupt lipid packing and redistribute between cellular membranes^36–39^. In NK cells, formation of an ordered membrane at the immune synapse is critical for cytotoxic function^29^. We find that, although oxysterols reduce membrane order, they do not induce the perforin sensitivity associated with more severe membrane disruption, consistent with the possibility that moderate alterations in membrane organisation contribute to impaired cytotoxicity without compromising cell viability.

Our findings further indicate that intracellular oxysterol metabolism influences NK cell function. Expression of the oxysterol-metabolising enzyme CYP7B1 restored cytotoxicity in oxysterol-exposed NK-92 cells despite persistent alterations in plasma membrane order. This dissociation between membrane order and cytotoxicity indicates that plasma membrane order alone does not fully explain the functional consequences of oxysterol exposure. The cellular mechanisms responsible for CYP7B1-mediated rescue therefore remain incompletely defined and warrant further investigation.

The use of NK 92 cells, which are being evaluated in clinical trials for cancer immunotherapy, highlights the potential relevance of these findings in a translational context (for example, NCT03383978)^40^. Oxysterols are produced within tumour microenvironments and may accumulate locally at concentrations sufficient to suppress NK cell function. Our data suggest that enhancing oxysterol metabolism could represent a strategy to improve NK cell activity in such environments. It is important to note that the motility and polarisation analysis were performed exclusively in primary murine NK cells. Therefore, the effects of CYP7B1 expression on these cellular processes in NK-92 cells remain unknown.

While 25-HC was shown to inhibit human NK cell cytotoxicity and granzyme B expression, the detailed mechanistic analysis described here, including membrane-order measurements, seahorse metabolic studies and CYP7B1 engineering, were performed in NK-92 cells. Future studies will be required to determine the extent to which these mechanisms operate in primary human NK cells.

These findings may extend to other cytotoxic lymphocytes. CD8⁺ T cells also rely on SREBP-dependent metabolic reprogramming^41^, raising the possibility that oxysterols similarly affect T cell function in tumours. More broadly, oxysterols may represent a class of lipid mediators that regulate immune cell function through combined effects on membrane organisation and metabolism.

Our studies focused on activated NK cells and relied primarily on in vitro systems, including cytokine-activated murine NK cells and NK-92 cells. While these models allow detailed mechanistic interrogation, they do not fully capture the spatial and metabolic complexity of tumour microenvironments. Furthermore, whether prolonged oxysterol exposure reshapes the phenotype of resting NK cells independently of cytokine-driven activation remains unknown. Future studies will be required to define how oxysterol metabolism shapes NK cell function in vivo.

## Data availability

The proteomics data generated in this study have been deposited in the PRIDE ProteomeXchange repository under accession code PXD078815. All other data supporting the findings of this study are available within the paper and its Supplementary Information files or from the corresponding author upon reasonable request.

## Author contributions

D.F. and C.C. conceived the study. C.C., C.K., M.A., D.B., C.F., E.R., S.S., I.T., K.P., A.A., B.D., X.W. performed experiments. C.C., C.K., M.A., E.R., and D.B., conducted data analysis. D.F. C.G., C.A. L.S., and V.K supervised the study. D.F., C.C., and C.K. wrote the manuscript with input from all authors.

## Competing interests

The author declares that a patent application related to the work described in this manuscript has been filed.

## Acknowledgements

This work was supported by the Taighde Éireann/Research Ireland (22/FFP-A/10326 and IRCLA/2023/1402) and European Research council (ERC-CoG-770769). C.C was supported by a Government of Ireland studentship (GOIPG/2018/2700). We thank the Flow Cytometry Core Facility and Comparative Medicine Unit at Trinity College Dublin for technical assistance.

## Declaration of generative AI and AI-assisted technologies in the manuscript preparation process

During the preparation of this manuscript, the authors used Copilot to assist with editing for clarity, grammar, and stylistic consistency. The authors critically reviewed, edited, and validated all outputs generated by this tool and take full responsibility for the accuracy, integrity, and originality of the content of the published article.

---

**Supplementary Figure 1.**
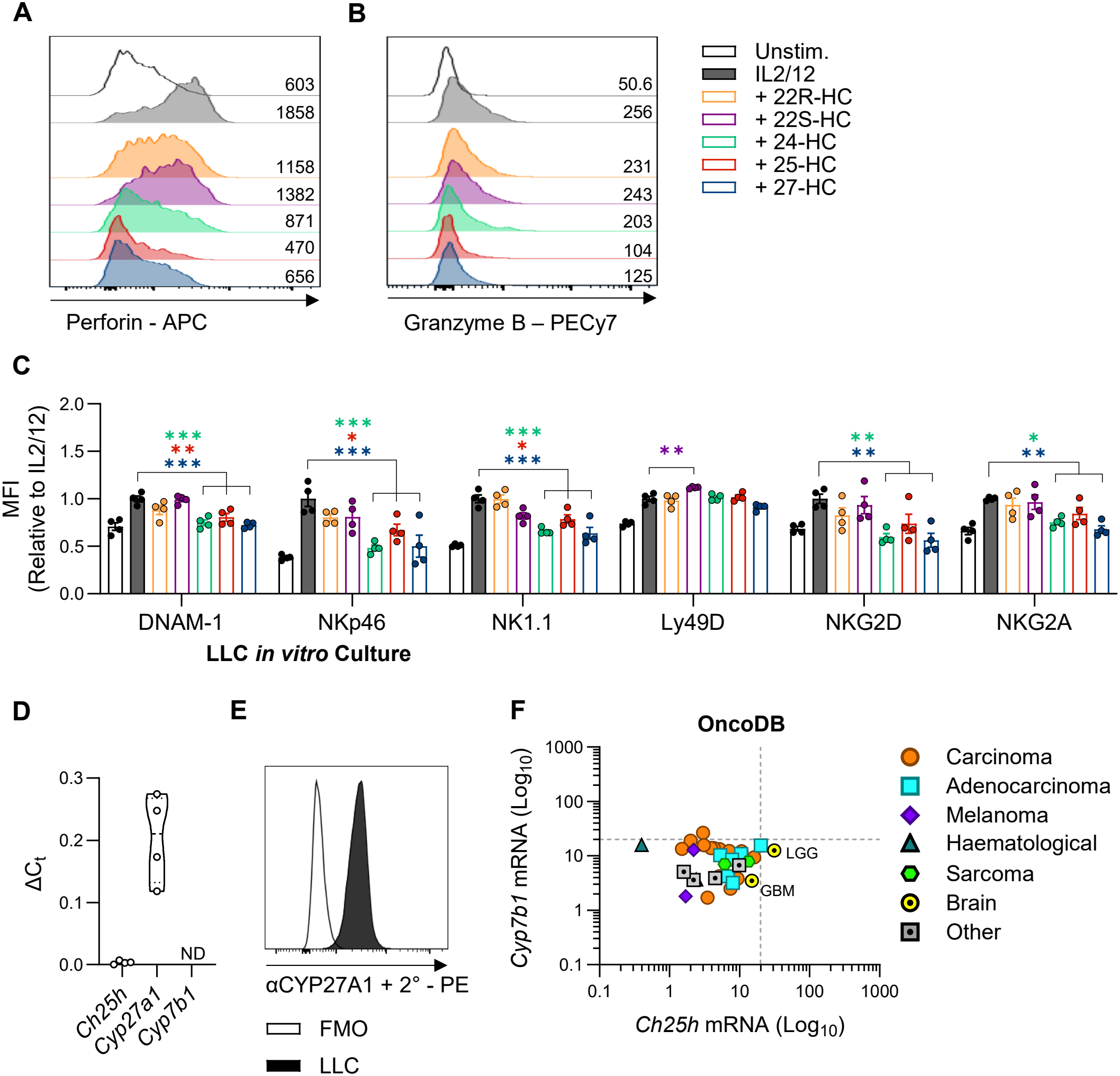
**(A-C)** Splenocytes were stimulated with IL2 (20 ng/mL) and IL12 (10 ng/mL) for 24 h alone, or in the presence of the oxysterols 22R-HC (5 µM), 22S-HC (5 µM), 24-HC (5 µM), 25-HC (2.5 µM) or 27-HC (5 µM). **(A)** The production of the cytotoxic proteins perforin **(B)** and granzyme B **(B)** was quantified by flow cytometry. **(C)** DNAM-1, NKp46, NK1.1, Ly49D, NKG2D and NKG2A expression on NK cells were measured by flow cytometry. **(D,E)** LLC cells were cultured *in vitro* before measurement of *Ch25h*, *Cyp27a1*, *Cyp7b1* and mRNA by RT-qPCR. Data is shown as ΔC_t_ relative to *Gapdh* housekeeping gene **(D)**. CYP27A1 protein expression was measured by flow cytometry **(E)**. **(F)** OncoDB has collected data, including RNAseq datasets, for over 10,000 cancer patients. Shape and colour of points correspond to class of cancer. *Ch25h* mRNA expression was plotted against *Cyp7b1* mRNA expression for 34 different cancers. Cancers with high *Cyp27a1* to *Cyp7b1* ratios and are highlighted. Statistical analysis was performed using a one-way ANOVA with Tukey’s post-test (C). SKCM, Skin Cutaneous Melanoma; UVM, Uveal melanoma; KIRC, Kidney Renal Clear Cell Carcinoma; KIRP, Kidney Renal Papillary cell carcinoma; ACC, Adrenocortical Carcinoma; DLBC, Diffuse large B-cell lymphoma; LIHC, Liver Hepatocellular Carcinoma; GBM, Glioblastoma; LGG, Low grade Glioma. ns, non-significant. *, p<0.05; **, p<0.001; ***, p<0.001.

**Supplementary Figure 2.**
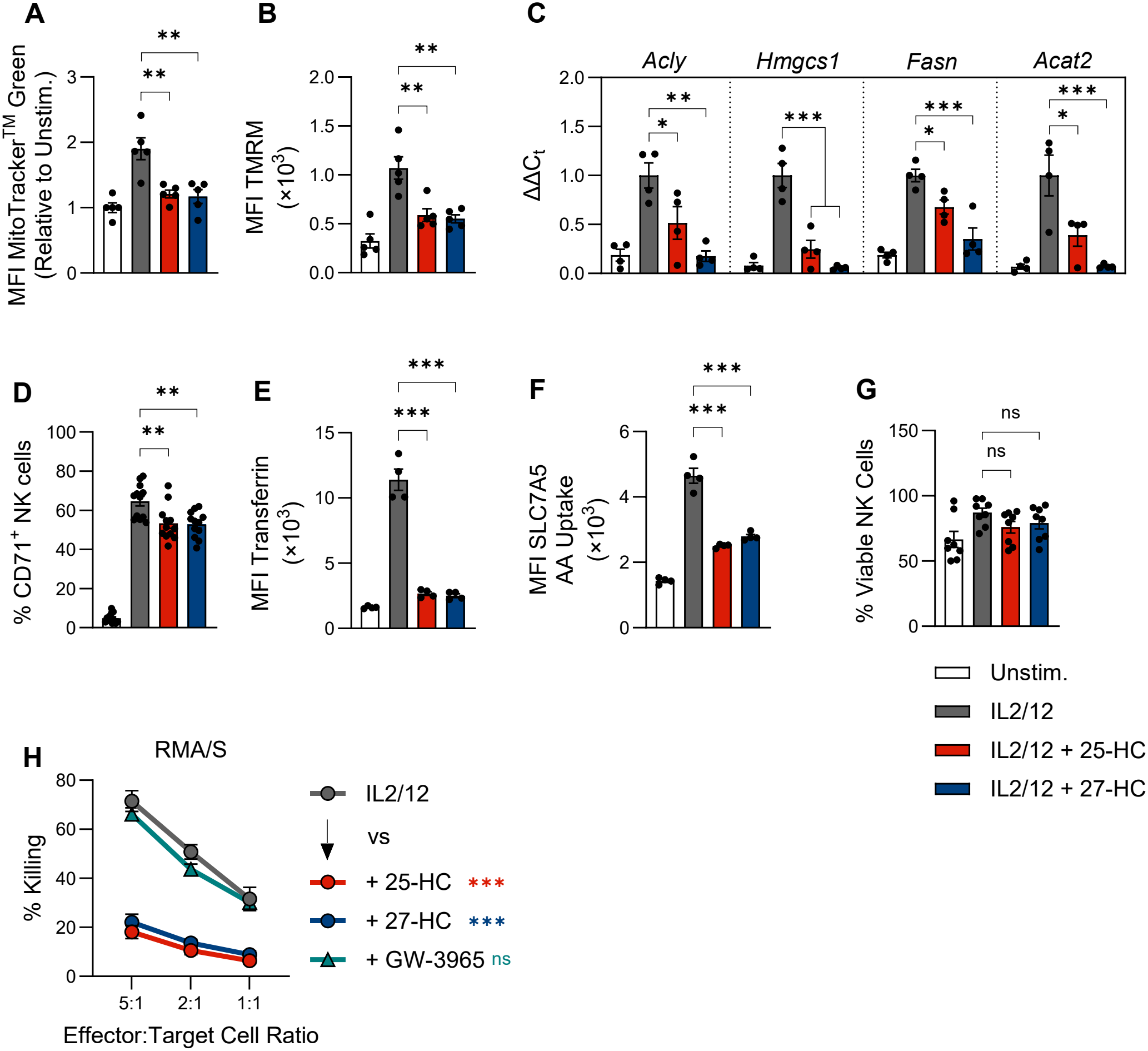
**(A-H)** IL15-expanded NK cells were stimulated with IL2 (20 ng/mL) and IL12 (10 ng/mL) for 18 h in the presence or absence of 25-HC (2.5 µM), 27-HC (5 µM) or GW-3965 (10 µM) for 18 h. Unstimulated NK cells were maintained in low dose IL15 (5 ng/mL). **(A)** MitoTracker^TM^ Green and **(B)** TMRM were used as measures of mitochondrial mass and mitochondrial inner membrane polarisation respectively and were measured by flow cytometry. **(C)** *Acly,* ATP citrate lyase; *Hmgcs1,* 3-hydroxy-3-methylglutaryl-CoA synthase 1; *Fasn,* fatty acid synthase; and *Acat2*, acetyl-CoA acetyltransferase 2 mRNA expression was measured by RT-qPCR. Data shown is ΔΔCt relative to *Gapdh*, glyceraldehyde-3-phosphate dehydrogenase and *Rplp0*, ribosomal protein lateral stalk subunit P0 housekeeping genes. **(D)** CD71 expression and **(E)** transferrin-AF647 (5 µg/mL) uptake were measured by flow cytometry. **(F)** Kynurenine (200 µM) uptake was used as a measure of SLC7A5 amino acid (AA) uptake and was measured by flow cytometry. **(G)** NK cell viability was measured using Zombie™ NIR staining and was measured by flow cytometry. **(H)** NK cell killing of RMA/S target cells was measured by fluorescence release cytotoxicity assay. Data is mean of at least 3 biological replicates across at least 2 experiments. Statistical analysis was performed using a one-way ANOVA with Tukey’s post-test (A,B,D-G) or a two-way ANOVA with Tukey’s post-test (C,H). ns, non-significant, *p<0.05, ** p<0.001, *** p<0.001.

**Supplementary Figure 3.**
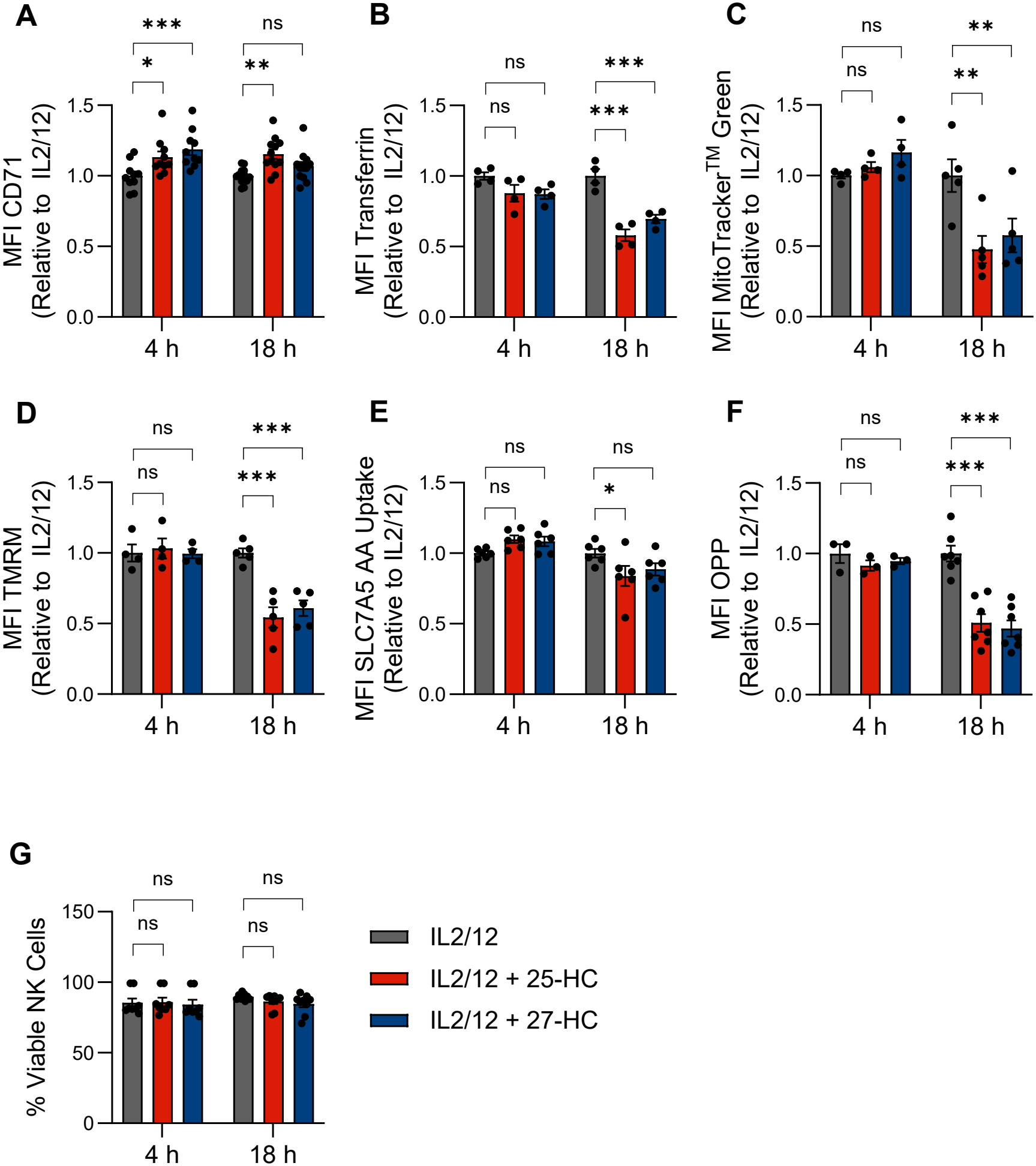
**(A-G)** IL15-expanded NK cells were stimulated with IL2 (20 ng/mL) and IL12 (10 ng/mL) for 24 h before treatment with 25-HC (2.5 µM) or 27-HC (5 µM) for a further 4 h or 18 h. Unstimulated NK cells were maintained in low dose IL15 (5 ng/mL). CD71 expression **(A)** and transferrin-AF647 (5 µg/mL) uptake **(B)** were measured by flow cytometry. MitoTracker Green^TM^ **(C)** and TMRM **(D)** were used as measures of mitochondrial mass and mitochondrial inner membrane polarisation respectively and were measured by flow cytometry. Kynurenine (200 µM) uptake **(E)** was used as a measure of SLC7A5 amino acid (AA) uptake, O-propargyl puromycin (OPP) (20 µM) incorporation into protein by NK cells **(F)** and NK cell viability **(G)** was assessed using Zombie™ NIR staining and was measured by flow cytometry. Data is mean of at least 4 biological replicates across at least 2 independent experiments. Statistical analysis was performed using a two-way ANOVA with Tukey’s post-test. ns=non-significant, *, p<0.05; **, p<0.001; ***, p<0.001.

**Supplementary Figure 4.**
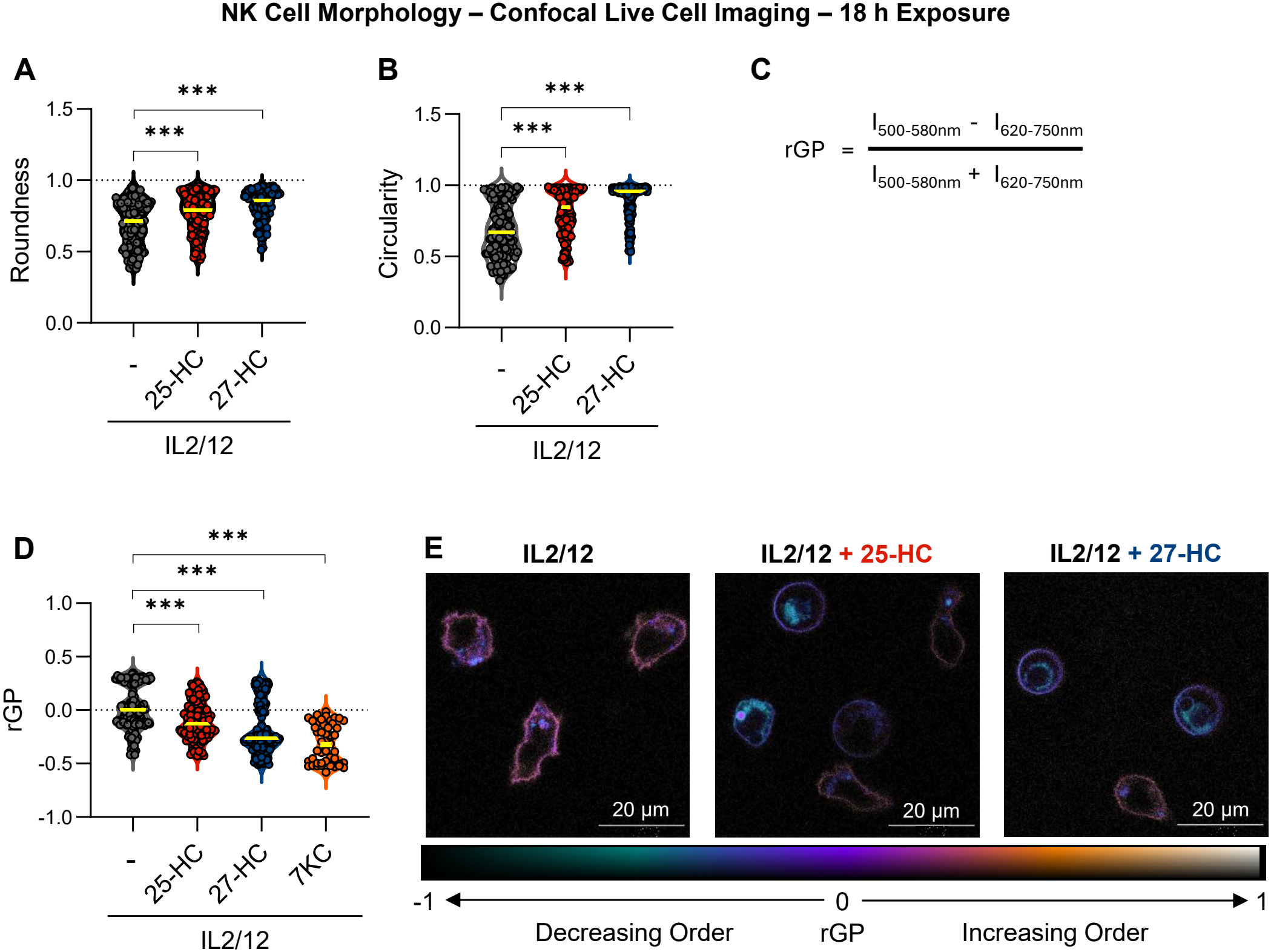
**(A,B,D,E)** IL15-expanded NK cells were stimulated with IL2 (20 ng/mL) and IL12 (10 ng/mL) for 24 h before treatment with 25-HC (2.5 µM), 27-HC (5 µM) or 7-KC (10 µM) for a further 18 h. NK cell morphology and plasma membrane structure was assessed using confocal live cell imaging. NK cell roundness **(A)** and circularity **(B)** were measured as an indicator of NK cell plasma membrane polarisation. Ratiometric generalised polarisation (rGP) of Di-4-ANEPPDHQ was calculated according to the indicated formula **(C)** used as an indicator of plasma membrane order **(D,E)**. Data is median of at least 50 cells from 3 biological replicates across 3 independent experiments. Statistical analysis was performed using a mixed-effects model (A,B,D). ***p<0.001.

**Supplementary Figure 5.**
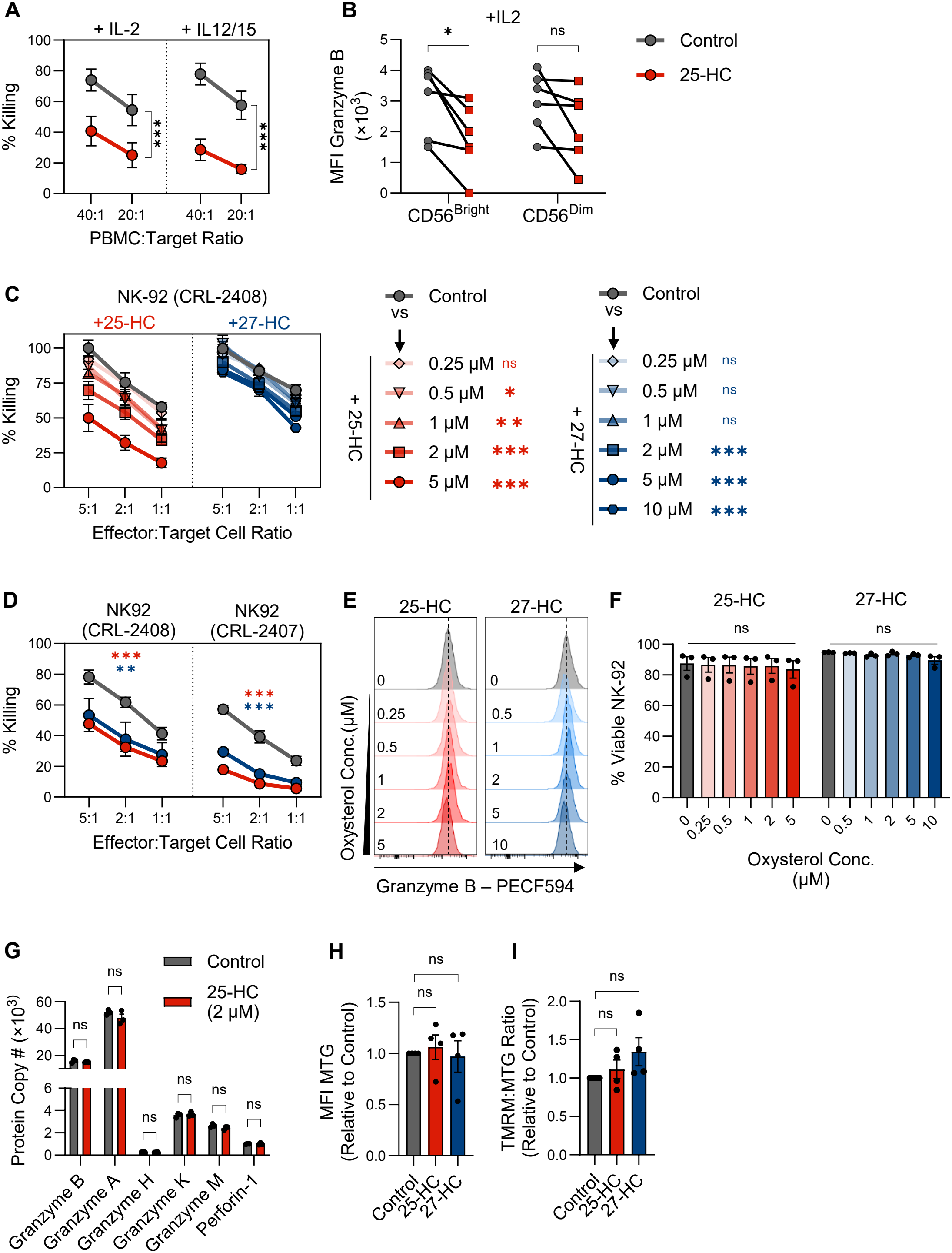
**(A,B)** PBMC isolated from healthy donors were stimulated with IL2 (500 IU/mL), or with IL12 (30 ng/mL) and IL15 (100 ng/mL) for 18 h. **(C-I)** NK-92 (CLR-2408) **(C,E-I)** or NK-92 (CLR-2407) **(D)** were cultured in the presence of 25-HC (2 µM), 27-HC (5 µM) (or at indicated concentrations) for 18 h. Cytotoxicity of K562 target cells was measured at the ratios shown by fluorescence release cytotoxicity assay **(A,C,D)**. Cytotoxic proteins were measured by flow cytometry **(B,E)** or quantitative proteomics **(G)**. Viability was assessed using Zombie™ NIR staining and was measured by flow cytometry **(F)**. MitoTracker^TM^ Green **(H)** and TMRM **(I)** were used as measures of mitochondrial mass and mitochondrial inner membrane polarisation respectively and were measured by flow cytometry. Data is mean +/- SEM of at least 3 independent experiments. Statistical analysis was performed using a repeated measures two-way ANOVA with Tukey’s post-test (A) or Šidák’s post-test (B), a two-way ANOVA with Dunnett’s post-test (C,F) or Tukey’s post-test (D), unpaired Student’s t-tests (G) or a on-sample t-test (H,I).

**Supplementary Figure 6.**
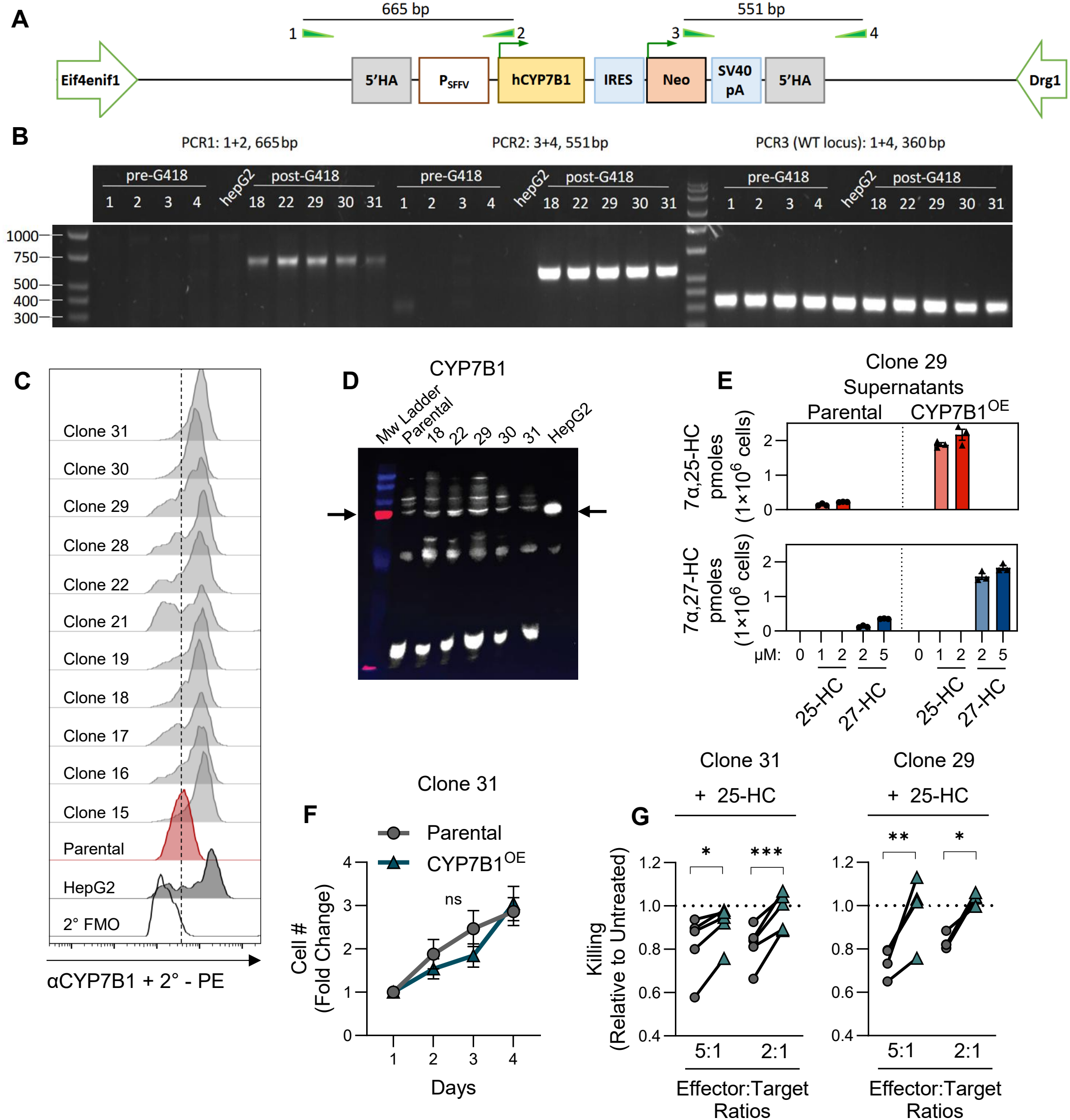
**(A)** Schematic of insertion of a gene cassette encoding human CYP7B1 into the H11 safe-harbour locus of NK-92 cells. **(B)** Genotyping to confirm the insertion of the gene cassette encoding human CYP7B1 following neomycin (G418) treatment. **(C,D)** CYP7B1 expression was confirmed in a number of clones by flow cytometry **(C)** or Western blot **(D)**. **(E-H)** Parental NK-92 cells and CYP7B1 over-expressing (CYP7B1^OE^) NK-92 cells were cultured in the presence or absence of 25-HC and 27-HC at the indicated concentrations for 18 h. Secreted 7α,25-HC and 7α,27-HC production was measured by LC/MS **(E)**. Data is mean ± SEM of 3 independent experiments. **(F)** Cell growth of parental and CYP7B1^OE^ NK-92 cells was measured using a fluorescence cell counter. Data is mean ± SEM of 4 independent experiments. **(G)** Parental NK-92 cells and CYP7B1^OE^ NK-92 cells were cultured in the presence or absence of 25-HC (2 µM) for 18 h. Cytotoxicity against K562 target cells was measured at the indicated ratios. Statistical analysis was performed using a two-way ANOVA with Šidák’s post-test (F-G).

## Notes

### Competing Interest Statement

The authors have declared no competing interest.

